# Single-cell RNA-seq pairing with ATAC-seq in computational multiomic analysis shapes inferred gene regulatory networks and longitudinal AML interpretation

**DOI:** 10.64898/2026.11.24.768982

**Authors:** Charles Zheng, Tianhua Zhai, Zexuan Wang, Li Shen

## Abstract

Computational integration of separately measured single-cell RNA sequencing (scRNA-seq) and chromatin accessibility (scATAC-seq) enables enhancer-linked gene regulatory network (GRN) inference, but the effects of RNA-ATAC partner selection and repeated RNA profile assignments on downstream networks remain incompletely characterized. In this study, we applied two previously published pairing constructions to a longitudinal pediatric acute myeloid leukemia cohort as inputs to SCENIC+ and found that they produced substantially divergent inferred networks: shared eRegulons exhibited median cell-type activity correlations of 0.72 to 0.81, whereas median target-gene Jaccard indices ranged from 0.07 to 0.10 across diagnosis and relapse samples. To separately quantify the effects of RNA partner selection and RNA reuse on the downstream network, we benchmarked pairing constructions against native-pairing SCENIC+ networks in peripheral blood and bone marrow datasets, with reuse multiplicities matched in the bone marrow comparison. In the bone marrow benchmark, inference-based pairing recovered more native RNA-ATAC partners than random pairing (982 versus 209 of 69,249 cells at reuse 2.008) but showed lower agreement across all seven network metrics. Across increasing reuse levels, the relative advantage of inference-based pairing reversed, accompanied by lower retention of within-cell-type AUCell variance than reuse-matched random pairing (94.9% versus 99.9% at reuse 2.008). A low-reuse random pairing approach was subsequently applied to the longitudinal leukemia cohort, substantially altering the inferred networks and yielding 55 candidate relapse-associated eRegulons, whose expression-score changes showed directional agreement in 59 paired adult AML patients. Our study demonstrates that cell-matching accuracy and cell-type activity correlation do not necessarily predict downstream GRN agreement, highlighting the importance of evaluating RNA reuse and input-construction sensitivity in multimodal regulatory inference.

**Graphical Abstract:** 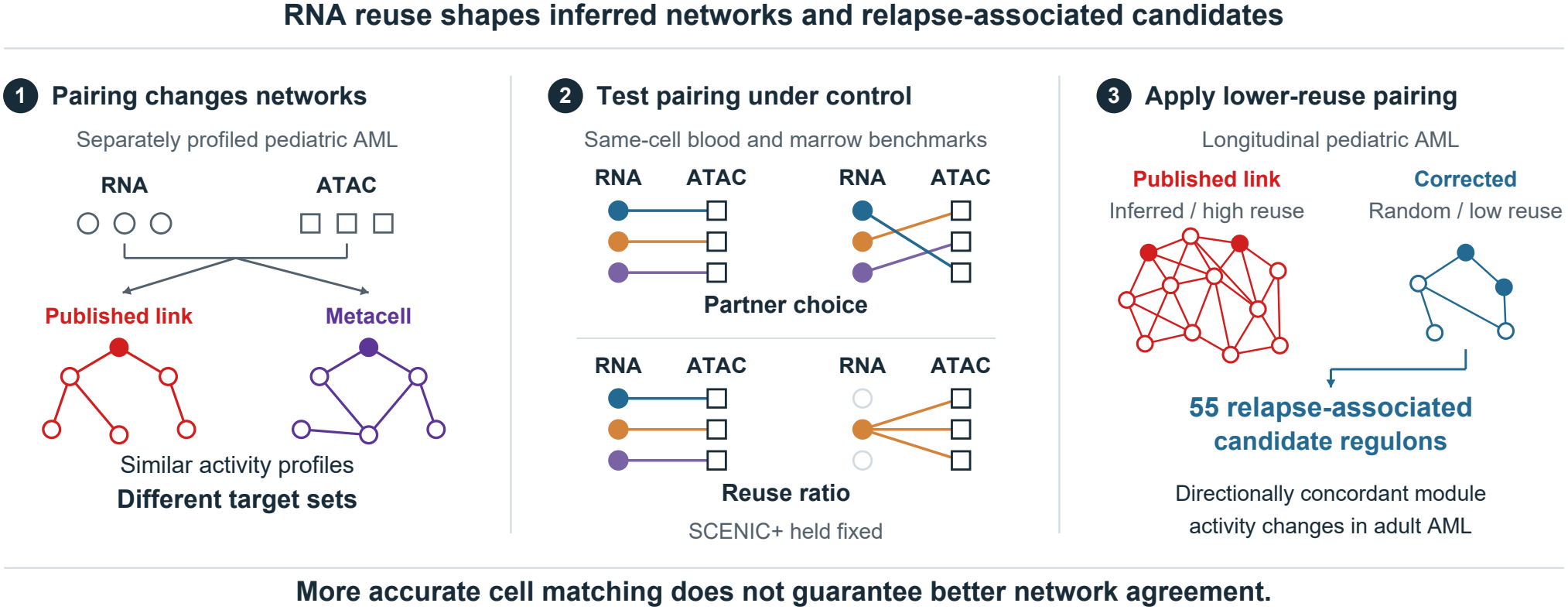

## Introduction

Gene regulatory networks (GRNs) are computational models of gene-gene interactions mediated by transcription factors and epigenetic mechanisms, and studying GRNs provides disease-specific insight into how cellular identity is established or disrupted (Badia-i Mompel et al., 2023). Identification of regulators through GRN inference from patient samples can contribute to understanding disease substates as well as nominating potential therapeutic targets for drug development (Bushweller, 2019; Assi et al., 2019; Adamo et al., 2023). However, computationally inferred GRNs and any biological conclusion drawn from these networks depend on how reliable the algorithms are at reconstructing the underlying regulatory relationships. Algorithms such as SCENIC (Aibar et al., 2017) use single-cell transcriptomics to infer transcription factor (TF) associations with target genes and score their activity. Chromatin accessibility, measured by the assay for transposase-accessible chromatin using sequencing (ATAC-seq), adds information about regulatory elements and connects information about TF binding sites with gene expression (Buenrostro et al., 2013). Methods such as SCENIC+ combine these molecular measurements to derive enhancer-linked regulatory networks (eGRNs) and extend expression-based TF-gene relationships to TF-regulatory region-target gene relationships (Bravo Gonzalez-Blas et al., 2023). Technologies that jointly profile RNA expression and chromatin accessibility in the same cell, enabling such methods, have also become increasingly available, such as the 10x Genomics Multiome (Houston, 2023), SNARE-seq (Chen et al., 2019), SHARE-seq (Ma et al., 2020) and NEAT-seq (Chen et al., 2022), but many valuable existing datasets contain assays performed on separate cells (Buenrostro et al., 2018; Satpathy et al., 2019; Granja et al., 2019; Lambo et al., 2023). Therefore, computational alignment is needed to pair the modalities through gene activity estimates, shared representations or prior regulatory information in order to infer downstream networks (Stuart et al., 2019; Granja et al., 2021; Cao and Gao, 2022). One such pairing strategy is to assign an RNA partner to each chromatin profile using gene-level estimates derived from the chromatin profiles (Lambo et al., 2023; Granja et al., 2021). Another strategy aggregates cells within a shared group into a metacell and pairs the resulting expression and accessibility metacells; SCENIC+ supports this form of pseudo-multiome construction (Bravo Gonzalez-Blas et al., 2023).

Recent benchmarks have evaluated RNA-ATAC integration through cell matching and downstream regulatory analyses, and some have shown that downstream peak-gene associations can be influenced by integration choices (Lance et al., 2022; Fu et al., 2025; Naqing et al., 2026). Pratapa et al. (2020) have further shown that GRN inference is sensitive to the input data, inference procedure, and reference used for evaluation. More directly, Gene Regulatory nETwork Analysis (GRETA) examined multimodal GRN inference using paired and unpaired settings as well as alternative analytical choices, while BEAR-GRN evaluated pairing perturbations and network stability (Badia-i Mompel et al., 2024; Karamveer et al., 2026). These studies have established that inferred GRNs can be substantially sensitive to pairing and analytical choices; however, the source of disagreement between alternative pairing constructions can be difficult to isolate. Unconstrained assignment of RNA partners to chromatin profiles may change which RNA profile is assigned to each chromatin profile (partner selection) and how often each RNA profile is assigned (pairing cardinality). An unrestricted assignment may repeatedly select a small subset of transcriptome profiles to be paired with chromatin data, whereas a one-to-one assignment prevents repeated use of the same transcriptome but does not necessarily select the most accurate partner. Therefore, improved cell-level matching does not guarantee better preservation of the inferred downstream regulatory network. In order to distinguish these effects, controlled comparisons are needed to hold the population of RNA and ATAC profiles being paired constant while varying how they are partnered. Experiments that vary the amount of RNA reuse and partner-selection accuracy separately could quantify their respective effects on agreement with a native network inferred from same-cell multiome data.

Additionally, developing trustworthy GRNs for pediatric acute myeloid leukemia (pAML), in which approximately 30-40% of patients ultimately relapse, with relapse involving both clonal evolution and changes in malignant-cell differentiation states (Bolouri et al., 2018; Egan and Tasian, 2023; Lambo et al., 2023), is particularly valuable. Integrating transcriptional and chromatin-accessibility profiles for GRN inference can be used to nominate potential transcription factors and regulatory interactions associated with relapse-related cellular programs (Bolouri et al., 2018; Lambo et al., 2023). Lambo et al. (2023) profiled pediatric AML across disease stages, and a careful analysis of such data can nominate regulatory programs associated with disease transition, especially in cancer relapse, while separating changes in cell-type activity from changes in cell-type proportions. However, Lambo et al. (2023) profiled ATAC and RNA modalities in separate cells. Therefore, in this study, we examined computational pairing within a fixed SCENIC+ analysis, beginning with two published ways to join RNA-ATAC profiles from a longitudinal pAML cohort to infer relapse-associated regulatory structure. We compared network membership, target set overlap and cell-type activity profiles for distinct joining strategies, then used two same-cell multiome datasets from peripheral blood and bone marrow to systematically quantify how RNA profile reuse, recovery of true RNA-ATAC partnership, inference-based versus random joining and metacell aggregation affected the predicted SCENIC+ network when compared to the predicted network from native RNA-ATAC pairing. Finally, we applied a low-reuse, random-pairing construction based on benchmarking results to the longitudinal AML cohort and predicted a 55-regulon set that is substantially different from the relapse-associated candidates nominated under the original high-reuse construction.

## Materials and methods

### Study design and datasets used

Lambo et al. (2023)’s longitudinal pAML resource separately profiled single-cell RNA sequencing (scRNA-seq; GSE235063; 353,948 cells) and single-cell ATAC sequencing (scATAC-seq; GSE235308; 328,041 cells) from 28 patients at diagnosis, remission and relapse, including malignancy and cell-type labels that this study retained. The published RNA-ATAC pairing (published link) and the SCENIC+-recommended pseudo-multiome pairing (metacell) were applied in parallel to malignant cells in Lambo et al. (2023)’s cohort. Subsequently, pairing rules and RNA reuse were varied in two separate same-cell multiome datasets, where the network inferred from native pairing provided the computational reference to evaluate predicted network agreement. A reduced-reuse, random construction was then applied to longitudinal pAML, and its nominated regulons were evaluated for expression-score agreement in an adult AML cohort (GSE327386).

Same-cell RNA-ATAC references were obtained from the 10x Genomics peripheral blood mononuclear cell (PBMC) granulocyte-sorted 10k dataset (10x Genomics, 2020), and the bone marrow mononuclear cell (BMMC) dataset from the NeurIPS 2021 integration resource (GSE194122) (Lance et al., 2022). In the PBMC cohort, 10,925 cells were retained after quality control and were assigned to 18 Leiden subclusters and annotated using canonical markers; per-cell activity analyses included 10,881 cells in 16 subclusters with at least 50 cells. BMMC was used in full (69,249 cells, 22 cell-types, 10 donors), with its deposited annotations and consensus peaks. Strata were defined as PBMC subcluster labels or BMMC cell-type and donor combinations (190 strata). External bulk RNA-seq counts were obtained from GSE327386 (Duy et al., 2021), containing paired diagnosis and relapse samples from 59 adult patients and 8 normal bone marrow samples.

### Pairing constructions in pediatric AML

Three primary pairing constructions were applied and evaluated in the pediatric AML cohort: published link, metacell, and corrected constructions. As used and published by Lambo et al. (2023), each ATAC cell was assigned the RNA profile specified by the deposited ArchR integration (Granja et al., 2021); cells with confidence below 0.5 or without a matching RNA profile were excluded. This pairing strategy is referred to as “published link”. The SCENIC+-recommended pairing strategy for separately measured modalities (Bravo Gonzalez-Blas et al., 2023) constructs metacells within cell-types by separately sampling and averaging *k* = 5 cells from each modality without replacement within each draw and pairing the resulting averaged profiles; cells could recur across draws. The number of metacells per cell-type was 2 round(min(*n*_*R*_, *n*_*A*_)*/k*), where *n*_*R*_ and *n*_*A*_ are the modality cell counts. Cell-types with fewer than 25 cells in either modality were excluded. This pairing strategy is referred to as “metacell”.

For the corrected construction, ATAC cells and eligible RNA profiles were independently permuted within patient, stage and cell-type strata. The *i*th ATAC cell (indexed from zero) was assigned the RNA profile at position *i* mod *n*_*R*_ of the permuted list, where *n*_*R*_ is the number of eligible RNA profiles. This assignment minimizes reuse, with at most *⌈n*_*A*_*/n*_*R*_*⌉* ATAC cells assigned to any RNA profile. Malignant and healthy cells were paired separately. Strata without eligible RNA cells were excluded, as was AML7_DX, which contained only 36 RNA cells for 2,591 ATAC cells. These exclusions removed 5.5% of malignant diagnosis ATAC cells and 3.8% of relapse cells, with 24 diagnosis and 21 relapse patients remaining.

For RNA profile *j*, let *u*_*j*_ denote its number of assigned ATAC cells. The reuse ratio was

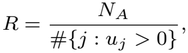

where *N*_*A*_ is the number of assigned ATAC cells. Within stratum *s*, at most min(*N*_*A,s*_, *N*_*R,s*_) distinct RNA profiles can be used. The minimum possible reuse, referred to as the scarcity floor, was therefore

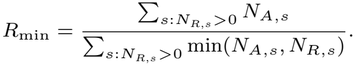

Distributions of RNA assignment counts (multiplicities), maximum multiplicity and the proportion of assignments involving reused RNA were also recorded.

### Benchmark pairing arms and matched reuse

SCENIC+ networks inferred from native PBMC and BMMC pairings were used as computationally derived references. In the alternative cell-pairing arms, ATAC profiles were held fixed while RNA partners were reassigned. Metacell arms averaged *k* = 5 or *k* = 10 cells per cell-type using the procedure above.

Inference with reuse assigned the nearest RNA profile to each ATAC cell. For BMMC assignments, Euclidean distances between unit-length (L2-normalized) canonical correlation analysis (CCA) embeddings of RNA expression and ATAC gene activity were used (Stuart et al., 2019). For PBMC assignments, ArchR gene integration was used (Granja et al., 2021). Inference 1to1 replaced nearest-neighbor assignment with minimum-cost bipartite matching on a sparse candidate graph, using CCA distances as costs and assigning each RNA profile exactly once. Unrestricted and within-stratum versions were also evaluated. Random 1to1 in stratum uniformly permuted RNA partners within each stratum.

Matched-reuse comparisons used inferred and random BMMC assignments at reuse ratios of 1.000, 1.406 and 2.008. For the inferred arms, 1.000 reuse was achieved by within-stratum one-to-one matching, whereas 2.008 was achieved by within-stratum nearest-neighbor assignment that allowed repeated selection of RNA profiles. Intermediate reuse between 1.000 and 2.008 was obtained by allowing a randomly selected fraction *f* of RNA profiles to be used for up to two assignments while allowing the remaining profiles at most one assignment. Values of *f* from 0.2 to 1.0 were examined; *f* = 0.6 gave reuse 1.406, within the target range of 1.35 to 1.45 used to approximate corrected pAML reuse.

For each inferred arm, the number of distinct RNA profiles and the multiplicity distribution of each stratum were recorded. For the corresponding random arm, the same number of RNA profiles was drawn uniformly without replacement from the eligible stratum. Then, the recorded multiplicities were applied to them, and the resulting profiles were assigned to shuffled ATAC cells. Thus, while eligible RNA pools and multiplicities were held fixed, different RNA identities could be used, reused or not used at all. Each matched-reuse arm used a single construction draw with seed 555. Network agreement was compared as the inferred-minus-random difference at each reuse level.

### Chromatin processing and network inference

pAML and PBMC fragments were aggregated per cell-type in pycisTopic; peaks were called with MACS3 v3.0.4, an implementation of MACS (Zhang et al., 2008), and 500-bp consensus regions were used to construct cisTopic objects (Bravo Gonzalez-Blas et al., 2019). For BMMC, the published peak-by-cell matrix was used without additional peak calling. Topic models were selected using pycisTopic evaluation; region sets selected from accessibility topics (patterns of co-accessible regions) by Otsu thresholding and cell-type differentially accessible regions (DARs) were used for cisTarget motif enrichment. To limit memory use, we applied a cell-type-stratified subsample of 100,049 cells for the pAML diagnosis DAR analysis, retaining at least 100 cells per type where available.

We ran SCENIC+ 1.0a2 (Bravo Gonzalez-Blas et al., 2023) with a gene search space extending 150 kb upstream and downstream, direct motif annotations, gradient-boosting importance for region-gene and TF-gene links (Moerman et al., 2019), and Spearman correlation for region-gene correlation scores. Default correlation, target-count and gene-set-enrichment thresholds were used to assemble enhancer-driven regulons (eRegulons), linking a TF to candidate regulatory regions and target genes. Each eRegulon was identified by its TF, annotation and two correlation signs: TF-gene and then region-gene, such as `ATF3_direct_+/+`. Identities were matched across networks after removing the target-count suffix. TF-gene correlation sign is distinct from the direction of longitudinal activity change, and opposite TF-gene signs for the same TF have disjoint targets. Each TF-region-gene relationship was recorded as a “triplet”.

Gene-based AUCell activity (Aibar et al., 2017; Van de Sande et al., 2020) was calculated as the area under the recovery curve of an eRegulon’s target genes among the top 5% of genes ranked by expression. These scores use RNA expression alone. For cross-stage analyses (diagnosis versus relapse), each eRegulon was scored separately using its target gene sets inferred from diagnosis and relapse samples (the two target-set vocabularies).

### Activity and network comparisons

For the published link and metacell comparisons, shared eRegulons were matched by identity within each stage, and we evaluated activity and network agreement of multiple pairing constructions, primarily through AUCell correlation and Jaccard index, respectively. Mean AUCell scores were calculated within each cell-type from cells in the published link arm and metacells in the metacell arm. Cell-types with at least 20 cells in the published link arm and 20 metacells in the metacell arm were retained, and Pearson correlations were calculated between the resulting cell-type profiles. Target-gene and target-region overlap were measured separately by the Jaccard index, |*A ∩ B*|*/*|*A ∪ B*|, where *A* and *B* are the two target sets. Median correlations and overlaps were reported across shared eRegulons within each stage. For each eRegulon and construction, 1,000 random gene sets were matched in size and the number of genes in each mean-expression bin (excluding the eRegulon’s own targets) and scored with AUCell. We then compared each eRegulon’s observed correlation with the 95th percentile of that eRegulon’s random-set correlations.

In PBMC and BMMC, native-pairing references were compared with the inferred, random or metacell constructions, and their agreement was measured at five levels. L1 was the Jaccard index of the top 100,000 region-gene pairs ranked by SCENIC+’s gradient-boosting feature importance, as well as the Spearman correlation of region-gene correlation coefficients across all candidate pairs. L2 was the Jaccard index of the top 100,000 TF-gene edges ranked by importance. L3 was the median target-gene Jaccard index across all shared eRegulons, with target-region overlap evaluated separately. L4 and L5 were Jaccard indices of the set of signed eRegulon identities and the set of TFs. Candidate region-gene pairs were identical across the cell-level pairing arms. Network size was also calculated as the observed triplet count divided by that of the native reference.

Per-cell activity agreement used the fixed reference-network regulons. For each ATAC cell, the reference-network AUCell score of its assigned RNA profile was compared with that of its native RNA profile. We calculated Spearman correlation within cell-types containing at least 20 cells after the dataset-specific population restrictions above and reported the median across cell-type-regulon combinations, excluding undefined correlations from constant activity profiles. For the RNA nearest-neighbor comparator, the RNA cell closest to each ATAC cell’s true partner within the same stratum in a 50-dimensional RNA principal component embedding (excluding the true partner) was assigned. Group-mean agreement compared mean arm and native-reference activities across cell-types. Exact-cell recovery is separately reported as the fraction of ATAC cells assigned their native RNA barcode; in BMMC, recovery was reported relative to the random expectation of one recovered cell per stratum (190 cells).

When comparing agreement at matched reuse across 1.000, 1.406 and 2.008 using BMMC, we evaluated stratum-mean AUCell agreement at each reuse ratio. Strata with at least 20 cells and cell-types with at least five eligible strata were included. For each reference regulon and cell-type, the mean assigned-profile and native-profile activities were correlated across donors, and the median Spearman correlation was reported across cell-type-regulon combinations. Total variance of AUCell activity across all assigned RNA profiles, defined as the sum of regulon-wise population variances, was compared to the total variance of the native-reference activities. Within-cell-type variance was calculated after subtracting each cell-type’s mean activity for each regulon, with each cell contributing equally. Both variances were reported as ratios relative to the native-reference variances.

### Longitudinal activity and regulon nomination

Guided by benchmarking in the BMMC and PBMC cohorts, within-stratum random pairing with minimum attainable RNA reuse was selected as the corrected construction for the longitudinal pAML cohort. Networks were inferred separately for diagnosis- and relapse-derived malignant cells under the published link and corrected constructions, producing a target-set vocabulary for each stage. Activity was averaged within patient, stage and cell-type to form pseudobulk units. Patient-cell-type pairs required at least 20 cells at each stage, yielding 94 paired units from 20 patients in the published link construction and 94 paired units from 19 patients in the corrected construction.

To distinguish regulon-specific changes from shifts in overall AUCell activity, we centered each patient-cell-type-stage unit by subtracting its mean activity across all regulons in the vocabulary. For the corrected construction, the diagnosis-derived and relapse-derived vocabularies contained 332 and 352 regulons, respectively, and each vocabulary was scored at both stages. Relapse-minus-diagnosis changes were averaged with equal weight across included cell-types within each patient, then across patients. Paired Wilcoxon signed-rank tests excluded zero differences, and their p-values were Benjamini-Hochberg (BH) adjusted within each vocabulary (Benjamini and Hochberg, 1995), with patients being the units of replication (Zimmerman et al., 2021; Squair et al., 2021).

Four cumulative criteria were applied to each construction to progressively filter distinct eRegulons: 1) identified in both diagnosis- and relapse-derived vocabularies (shared); 2) agreement in the direction, or sign, of activity change under both vocabularies (directional); 3) malignant and healthy effects having different signs in at least one vocabulary (selective), and 4) agreement of the cell-type-specific mean change with the overall direction in at least four of six malignant cell-types under both vocabularies (cell-type robust).

For the third criterion, healthy cells from the same patients were paired under the corrected construction and scored with malignant-network vocabularies. For the fourth criterion, cell-type eligibility required paired units from at least five patients. Six malignant cell types were eligible in both constructions: early basophils, early erythrocytes, granulocyte-monocyte progenitors (GMP), hematopoietic stem cells (HSC), monocytes and progenitor cells, and these six cell-types constituted the primary analysis. Common lymphoid progenitors (CLP) was eligible only in the corrected arm (and not published link), so a seven-cell-type (including CLP) sensitivity analysis was conducted as a supplement.

In a parallel analysis, centered activity was analyzed with a linear mixed model containing fixed effects of stage and cell-type and a patient random intercept. Significant eRegulons were selected based on Benjamini-Hochberg *q <* 0.05 and same-sign under both vocabularies. Calibration of this model was further examined in both constructions by sampling 100 regulons per vocabulary and refitting over 20 permutations. Stage labels were swapped, with fifty-percent chance, independently within patient-cell-type pairs; swaps were not synchronized across a patient’s cell-types. The fraction of successful fits with nominal *p <* 0.05 and a Kolmogorov-Smirnov test of *p*-value uniformity were recorded.

### Expression-score evaluation in adult AML

The 201 regulons shared between the corrected diagnosis and relapse networks were scored in adult bulk RNA-seq samples using AUCell over the top 5% of within-sample gene ranks, using only the target genes present in the expression matrix. To account for sample-level activity differences, we subtracted the sample’s mean over these 201 regulons from each regulon’s score and oriented the centered scores by the sign of each regulon’s pediatric effect (*d*_*r*_ *∈ {*+1, *−*1*}*). These oriented, centered scores were then averaged over the 55 nominated regulons to obtain the primary module score:

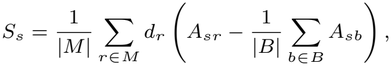

where *M* is the nominated set, *B* the background of 201 regulons and *A*_*sr*_ the AUCell score for regulon *r* in sample *s*. After orientation, a positive diagnosis-to-relapse change would indicate agreement with the direction of change in the pAML cohort, and a negative diagnosis-to-relapse change would indicate disagreement. Across the 59 paired adult patients, module changes were tested using the Wilcoxon signed-rank test; the same procedure was applied to individual regulon changes without multiple-testing correction.

To assess whether the findings depended on the scoring method, we also applied two alternatives to AUCell: rank-normalized singscore-based (Foroutan et al., 2018) and mean standardized-expression scores as supplementary analyses.

Three null distributions, each containing 2,000 draws, were then used to evaluate the observed module change. In null A, the sign of each patient’s 55-regulon module relapse-minus-diagnosis score was randomly flipped. In null B, each regulon’s targets were replaced by a size-matched random gene set drawn from genes detected in at least 10% of adult samples, retaining the regulon’s pediatric orientation and the observed centering offset. In null C, sets of 55 regulons were sampled without replacement from the 201-regulon background, keeping each sampled regulon’s pediatric orientation. For all three nulls, the test statistic was the mean module change across patients.

For null A, two-sided empirical p-values were calculated as (1 + #*{*|*T*_*b*_| *≥* |*T*_obs_|*}*)*/*(2000 + 1). For nulls B and C, upper-tail empirical p-values were calculated as (1 + #*{T*_*b*_ *≥ T*_obs_*}*)*/*(2000 + 1) to test whether the observed oriented module change exceeded the corresponding random-target or random-module distribution. Here, *T*_*b*_ is the statistic for null draw *b* and *T*_obs_ is the observed statistic (Phipson and Smyth, 2010).

### Composition and within-cell-type activity change

Pediatric module scores were calculated from the same 55 regulons after centering each regulon’s activity over the full stage vocabulary and orienting it by the direction of its pediatric effect. Oriented scores were used for the primary analysis, and unoriented scores for the secondary analysis (Supplementary Data 6). For patient *p*, cell-types observed at both stages were retained (at least two types), and cell-count weights *w*_*pct*_ were normalized over those types at each stage *t ∈ {D, R}* (diagnosis or relapse). With unit module activity *m*_*pct*_, total change was decomposed as

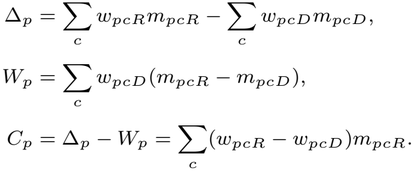

Here *W*_*p*_ measures within-cell-type activity change with diagnosis composition fixed, and *C*_*p*_ is the residual composition component. Patient-level components were tested with Wilcoxon signed-rank tests; the composition share was 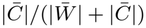, where bars denote means across patients. The six-cell-type analysis used the malignant cell-types listed above, with CLP included in a sensitivity analysis. The secondary descriptive pooled display used raw, uncentered and unoriented module scores from each cell’s own-stage vocabulary, with cell-type proportions pooled across patients.

### Maturity axes and functional annotation

Two maturity axes were constructed from the 30 markers per cell-type reported by Lambo et al. (2023): HSC minus monocyte, and (HSC plus progenitor) minus (monocyte plus GMP). For genes present in the adult expression matrix, the axis score was the AUCell score of the positive marker set minus that of the negative set, with higher scores indicating greater primitivity. Oriented module changes were regressed on axis changes across 59 patients by ordinary least squares to estimate *R*^2^, intercept and slope. Given that the module targets and the maturity axis partially overlap, the regression was rerun with intact axes after removing overlapping markers from all 201 regulon target sets and recalculating centered module scores. Size-matched or detection-rate-matched random axes were evaluated with 2,000 draws.

For functional annotation, targets were separated by TF-gene correlation sign, which is distinct from pediatric activity-change orientation. Targets of the 55 regulons were pooled by sign as the foreground and tested against GO Biological Process 2025, Reactome 2024 and MSigDB Hallmark 2020 libraries (Ashburner et al., 2000; Milacic et al., 2024; Liberzon et al., 2015) from Enrichr (Kuleshov et al., 2016) with the background defined as the union of targets of the 201 shared regulons, restricted to genes detected in at least 0.1% of malignant RNA cells at the relevant stage. Annotated gene sets containing 10 to 500 genes in the analysis background were tested using one-sided Fisher’s exact tests. BH correction was applied separately within each annotation database, target-set vocabulary, and TF-gene correlation sign, and a supplementary analysis repeated this after removing ribosomal protein genes from foreground and background. Terms significant at *q <* 0.05 under both vocabularies were considered shared. Then, TF-specific targets were pooled by sign and classified specifically by enrichment for neutrophil degranulation and eukaryotic translation elongation (terms strongly enriched in the pooled positive- and negative-sign target sets) respectively. Unless otherwise specified, tests were two-sided.

A robustness analysis was also performed by repeating eRegulon selection from the fixed 201-regulon pool and determining activity-change directions after excluding each pediatric patient in turn, then evaluating the resulting regulon sets in the omitted patient and the adult cohort, with inferred networks, score panels and centering held fixed. Cell-type eligibility was either fixed or recomputed after each pediatric patient omission. Adult module changes and pediatric decomposition components were also recalculated after omitting each patient, with the 55 regulons and their orientations fixed.

## Results

### Two constructions preserve broad activity profiles while changing inferred target sets

Our initial aim was to identify relapse-associated gene regulatory networks by analyzing the cohort of Lambo et al. (2023), which profiled scRNA-seq and scATAC-seq on different cells from 28 pAML patients at diagnosis, remission and relapse. The published link approach was used to join the two modalities (Figure 1A). The metacell approach recommended by SCENIC+ (Bravo Gonzalez-Blas et al., 2023) was also implemented (Figure 1B). The two pairing methods were implemented in parallel, and the resulting paired profiles were used as inputs to the SCENIC+ algorithm (Bravo Gonzalez-Blas et al., 2023) that has been applied in diverse biological studies (Lorenzi et al., 2026; Planell et al., 2025; Xu et al., 2025) and evaluated in recent benchmarks (Badia-i Mompel et al., 2024). The SCENIC+ algorithm was then applied to malignant cells, following the cell-type annotations of Lambo et al. (2023), separately in the diagnosis and relapse stages with 25 and 21 usable samples, respectively, to examine longitudinal differences in inferred networks.

**Figure 1.**
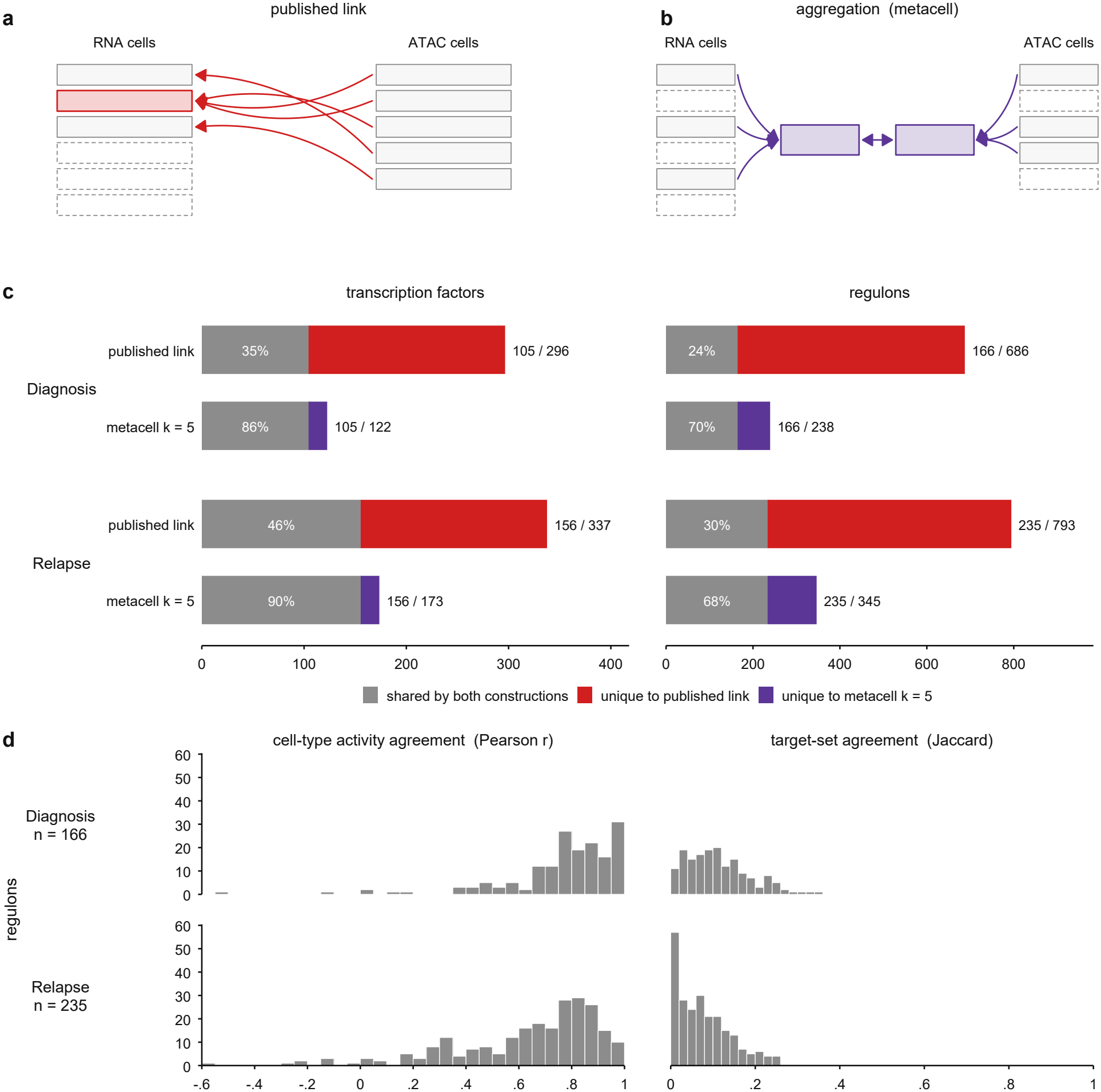
Two RNA-ATAC constructions yield different inferred target sets while cell-type activity profiles remain correlated. Schematics of **(a)** the published link construction and **(b)** the metacell construction. **(c)** TF and eRegulon membership under the two SCENIC+ constructions; red denotes the regulators specific to published link, purple specific to the metacell construction, and gray denotes the shared regulators. **(d)** Agreement across those same shared eRegulons: Pearson correlations between cell-type mean AUCell profiles (left) and target-gene Jaccard indices (right).

Both constructions used the same stage-specific chromatin processing, and thus the same underlying ATAC data, and differed in how RNA and ATAC profiles were joined and aggregated, yet the two constructions produced substantially different inferred networks. The published link construction yielded, at diagnosis, 686 eRegulons for 296 transcription factors and the metacell construction 238 eRegulons for 122 factors; at relapse the counts were 793 eRegulons (337 factors) and 345 eRegulons (173 factors) (Figure 1C), with multiple eRegulons possible for each TF (Methods). Of the factors identified in the metacell networks, 105 of 122 (86%) at diagnosis and 156 of 173 (90%) at relapse also appeared in the published link networks. The same comparison for eRegulons gave 166 of 238 (70%) and 235 of 345 (68%); these shared eRegulons were only 24% and 30% of the published link eRegulons (Supplementary Data 1). Within the shared factors, 87 (diagnosis) and 133 (relapse) carried at least one identically named eRegulon in both constructions.

On the identical set of shared eRegulons, activity patterns across cell-types largely agreed between the constructions, whereas target sets did not (Figure 1D). Comparing 15 cell-types at diagnosis and 14 at relapse, the median Pearson correlation was 0.81 at diagnosis (interquartile range 0.73-0.92; 90% of 166 eRegulons above 0.5) and 0.72 at relapse (IQR 0.50-0.84; 74% of 235 eRegulons above 0.5). However, for the same eRegulons, the median Jaccard index of target genes was 0.10 at diagnosis (IQR 0.05-0.15) and 0.07 at relapse (0.02-0.11), and that of target regions was 0.09 and 0.05. Therefore, although the activity patterns captured by the two arms resembled each other, the target sets nominated for each eRegulon, which relied more on combined RNA-ATAC evidence, had substantially lower overlap.

Size- and expression-matched random gene sets scored with AUCell in both constructions gave median cell-type profile correlations of 0.39 at diagnosis and 0.31 at relapse. Only 67% (111 of 166) and 53% (124 of 235) of shared eRegulons had profile correlations exceeding the 95th percentile of their corresponding random-set distributions (Supplementary Data 2). Finally, the published link arm had RNA reuse ratios of 15.88 and 14.30 at diagnosis and relapse, respectively, motivating an assessment of whether reducing reuse affects inferred regulons and their target sets. Because native same-cell RNA-ATAC measurements were unavailable for this cohort, multiome datasets in which RNA and ATAC were measured from the same nucleus were used to examine the effects of pairing construction and RNA reuse under controlled conditions.

### Native-pairing comparisons separate network agreement from exact-cell recovery and identify RNA reuse as a contributor to disagreement

A 10x Genomics peripheral blood mononuclear cell (PBMC) dataset (10,925 cells in 18 subclusters) and a bone marrow mononuclear cell (BMMC) dataset from a NeurIPS 2021 multiome resource (Lance et al., 2022) (69,249 cells, 22 cell-types, 10 donor labels, 4 sites and 13 batches) were used. SCENIC+ (Bravo Gonzalez-Blas et al., 2023) was run on the native pairing and provided the native-pairing reference network for each dataset (PBMC: 245 eRegulons for 111 TFs; BMMC: 221 eRegulons for 154 TFs), which served as the benchmark for comparing subsequent pseudo-multiome pairing methods, with the underlying ATAC data held fixed and RNA partners reassigned in the cell-level constructions.

Six pairing constructions are shown in Figure 2A. “Inference with reuse” gave reuse 1.83 over 37,923 distinct RNA profiles in BMMC and 6.10 in PBMC. “Inference 1to1” and “inference 1to1 in stratum” both achieved a reuse ratio of 1. In BMMC the two unrestricted inference arms assigned 38% (reuse) and 42% (1to1) of ATAC cells an RNA partner of another cell-type, and 76% and 77% a partner carrying another donor label. Therefore, “Random 1to1 in stratum” isolates the contribution of stratum membership. The remaining two arms use SCENIC+ metacells of *k* = 5 or *k* = 10 cells.

**Figure 2.**
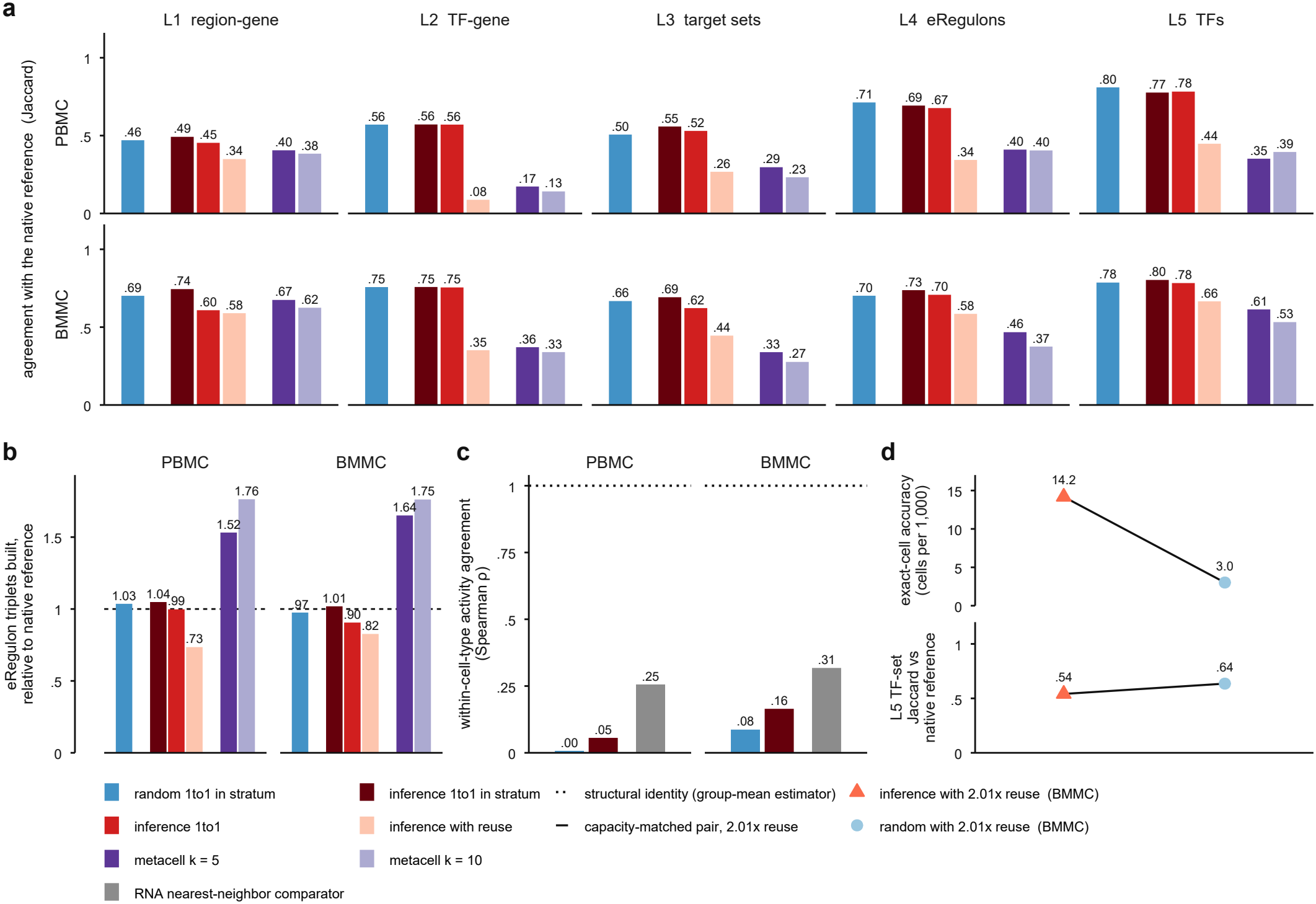
Pairing constructions differ in agreement with native-pairing SCENIC+ networks. **(a)** Network agreement at five levels: region-gene pairs (L1), TF-gene edges (L2), eRegulon target-gene sets (L3), signed eRegulon identities (L4) and TF identities (L5). **(b)** TF-region-gene triplet counts relative to the native reference; a dashed line is drawn at 1.00. **(c)** Per-cell activity agreement for random and inferred within-stratum one-to-one assignments and the RNA-nearest-neighbor comparator. The dotted line at 1.00 denotes group-mean agreement preserved by within-stratum permutation, not a per-cell matching ceiling. **(d)** BMMC inferred and random assignments at reuse 2.008, matched for within-stratum multiplicities; exact-cell recovery per 1,000 ATAC cells (upper) and TF-set Jaccard agreement (lower).

Network agreement, quantified by Jaccard indices across five levels, varied across pairing constructions (Methods; Figure 2A). The candidate region-gene pairs were identical across cell-level pairing arms, so the L1 Jaccard index reflects overlap among the highest-importance candidates. The two in-stratum 1to1 arms, inferred and random, were close at every level. In BMMC the inferred arm was higher by 0.0006 (L2) to 0.043 (L1); in PBMC the difference ranged from *−*0.033 (L5) to +0.052 (L3), while both arms had L2 values of 0.56 (Figure 2A; Supplementary Data 2). At the TF-gene level, 1to1 pairing without reuse gave L2 values of 0.75 (BMMC) and 0.56 (PBMC), whereas unrestricted reuse gave 0.35 and 0.081 (Figure 2A). The metacell arms showed lower agreement with the reference than the in-stratum arms in almost every category: in L2 (BMMC 0.36 and 0.33 for *k* = 5 and *k* = 10; PBMC 0.17 and 0.13), L3 (BMMC 0.33 and 0.27; PBMC 0.29 and 0.23), L4 (BMMC 0.46 and 0.37; PBMC 0.40 and 0.40) and L5 (BMMC 0.61 and 0.53; PBMC 0.35 and 0.39). When network sizes were compared relative to the number of TF-region-gene triplets in the reference (137,189 in PBMC; 177,115 in BMMC), the in-stratum random and inferred arms produced networks of comparable size (1.03 and 1.04 in PBMC; 0.97 and 1.01 in BMMC, respectively), whereas the unrestricted reuse arm produced 0.73 and 0.82 (Figure 2B). Metacell networks were larger than the reference across both datasets (1.52 and 1.76 in PBMC; 1.64 and 1.75 in BMMC).

Per-cell activity agreement was evaluated using the reference-network regulons (Figure 2C; PBMC 10,881 cells in 16 subclusters, BMMC 69,249 cells in 22 cell-types). For the in-stratum random and inferred arms, the medians were 0.0036 and 0.052 in PBMC and 0.083 and 0.16 in BMMC. The grey bar represents the RNA nearest-neighbor comparator, with correlations of 0.25 (PBMC) and 0.31 (BMMC); it reuses RNA profiles 2.08-fold in PBMC and 1.98-fold in BMMC. The dotted line at 1 marks the correlation of group-mean profiles, an estimator of the kind used in Figure 1D. Because a permutation within a stratum leaves group means unchanged, this estimator equals 1.0 for the in-stratum random arms and is insensitive to within-stratum assignment.

Finally, we tested in an isolated experiment whether inferring the correct RNA partner corresponds to stronger recovery of the reference and thus compared inference within stratum with random assignment within stratum while keeping reuse fixed (2.008 in BMMC, 34,488 distinct RNA profiles used; Figure 2D). Random within stratum, as expected, performed much worse than inference in recovering the true multiome matching assignment: the inferred arm assigned the native partner to 1.4% of ATAC cells (982 of 69,249) and the random arm to 0.30% (209; 190 expected by chance within strata). However, when measuring recovery of the TF set derived from native multiome pairing, the random arm achieved higher agreement (Jaccard 0.64 against 0.54 for inference). The random arm was also higher at L1-L4 (for example L2, 0.39 against 0.35; at L1, 0.674 against 0.666). Under one-to-one constraints, exact-cell recovery was 1.6% for inferred and 0.27% for random in BMMC, and 0.96% and 0.17% in PBMC (10,881 cells); unrestricted inferred arms recovered less than 0.5% (BMMC 0.20% and 0.22%; PBMC 0.49% and 0.45%; Supplementary Data 2).

### The relative advantage of the inference-based approach over random pairing degrades and reverses at greater reuse levels

Next, the performance of the two arms was measured at various reuse ratios that are relevant to the longitudinal AML cohort. In the same BMMC data (69,249 cells; 190 donor-cell-type strata), an inferred and a random assignment were constructed at each of three levels. The three levels used 69,249, 49,262 and 34,488 distinct RNA profiles, corresponding to reuse 1.000, 1.406 and 2.008 (Supplementary Data 3). At each reuse level, the random arm’s per-stratum multiplicity distribution reproduced that of the inferred arm exactly, as intended. In this matched-reuse comparison, the inferred arm exceeded the random arm in exact native-partner recovery at every level (Figure 3A). It recovered the native partner for 1,074, 1,060 and 982 of 69,249 cells at reuse 1.000, 1.406 and 2.008 (fractions 0.0155, 0.0153 and 0.0142), compared with 187, 194 and 209 cells for the random arms (0.00270, 0.00280 and 0.00302). Relative to the random expectation, the inferred arm reached 5.7, 5.6 and 5.2 times that expectation and the random arms reached 1.0, 1.0 and 1.1 times (Figure 3A). Exact recovery in the inferred arm declined slightly across the levels.

**Figure 3.**
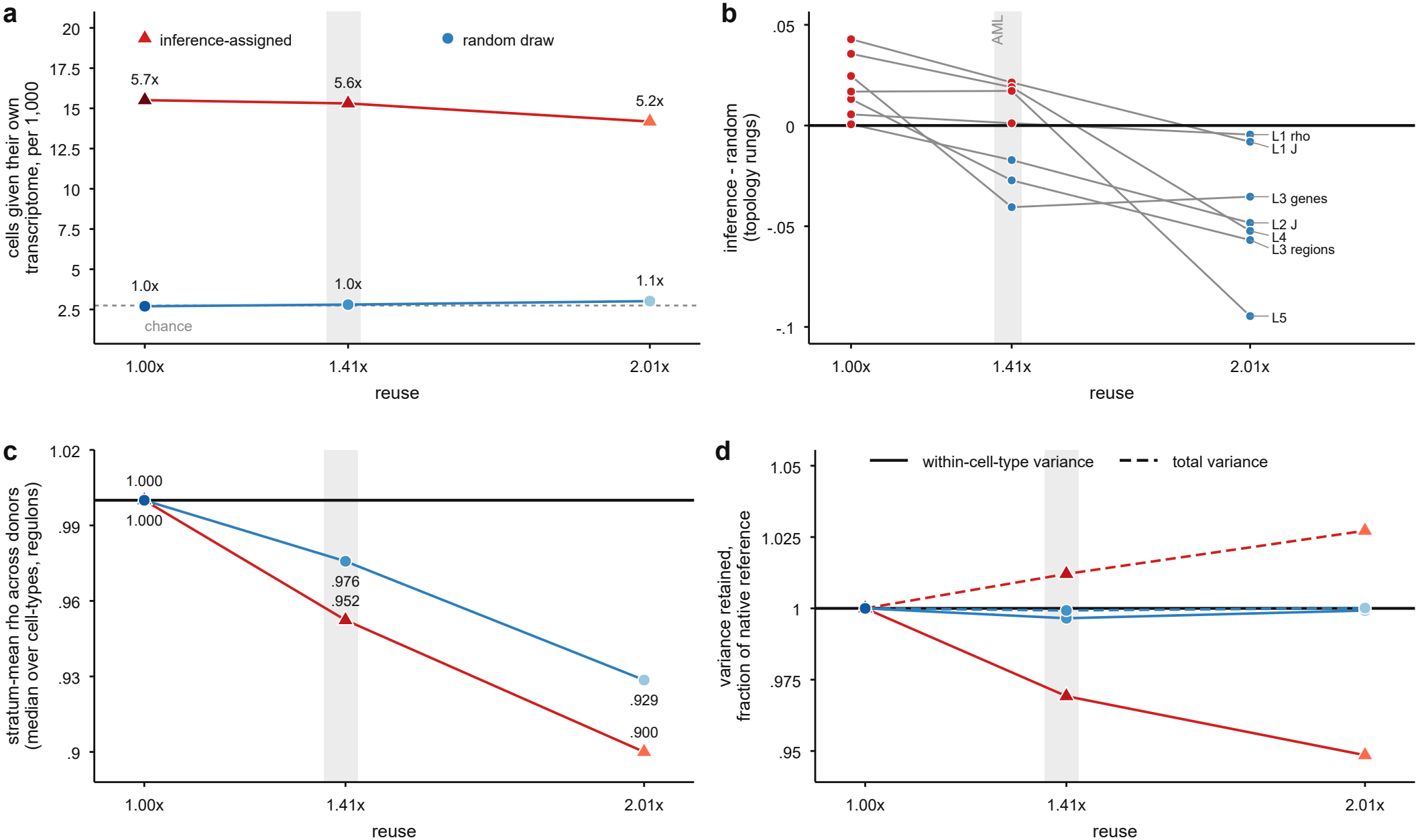
The inferred-versus-random network contrast changes across matched reuse levels. BMMC comparisons at reuse ratios of 1.000, 1.406 and 2.008 of **(a)** exact native-partner recovery per 1,000 ATAC cells (dashed line marks the stratified random expectation of 190 recovered cells, or 2.74 per 1,000; labels give fold over this expectation), **(b)** inferred-minus-random differences in seven network metrics, including region-gene Jaccard and Spearman correlation of region-gene correlation coefficients (L1), TF-gene Jaccard (L2), target-gene and target-region Jaccard (L3), signed eRegulon-identity Jaccard (L4) and TF-identity Jaccard (L5), **(c)** agreement with native donor-stratum mean AUCell activity, calculated across donors for each cell-type and reference regulon and summarized as the median Spearman correlation across these combinations, **(d)** within-cell-type (solid) and total (dashed) AUCell variance relative to native pairing. The grey band spans the reuse achieved by the corrected pAML construction, 1.3625 at diagnosis to 1.4302 at relapse; the matched comparison at 1.406 falls within this range.

The two methods were subsequently evaluated at the three reuse ratios for all five previously defined levels of agreement and the two additional metrics (Methods; Figure 3B). Across the three tested reuse ratios (1.000, 1.406 and 2.008), agreement with the native-pairing network declined under both inferred and random pairing across all seven network metrics (Supplementary Figure S3). The plotted quantity is the inferred arm minus the random arm for these single construction draws. At reuse 1.000, all seven differences were positive, from +0.0006 (TF-gene top-100,000 Jaccard) to +0.043 (top-100,000 region-gene links). At 1.406 four were positive (agreement of region-gene correlation coefficients +0.0011, region-gene top-100,000 Jaccard +0.021, eRegulon sets +0.019, TF sets +0.017) and three negative (TF-gene top-100,000 Jaccard *−*0.017, target genes *−*0.041, target regions *−*0.027). At 2.008 all seven were negative, from *−*0.0045 (agreement of region-gene correlation coefficients) to *−*0.095 (TF sets). The TF-set Jaccard index (L5) was 0.797 versus 0.780 at 1.000, 0.721 versus 0.704 at 1.406 and 0.541 versus 0.635 at 2.008. The number of eRegulons called also differed between arms (229 inferred versus 235 random at 1.000, 229 versus 199 at 1.406 and 156 versus 172 at 2.008), so the set-overlap readouts partly reflect network size (Supplementary Data 4).

Next, stratum-mean AUCell agreement was compared across the matched-reuse arms (221 regulons, 19 cell-types; Figure 3C). While under 1-to-1 pairing both arms were permutations of the true pairing and therefore had no difference in averaged activity, the random arm showed higher agreement at the two higher reuse levels (0.976 versus 0.952 at 1.406 reuse, 0.929 versus 0.900 at 2.008 reuse).

Finally, the variance retained by each arm was calculated. Again, under 1-to-1 assignment both arms retain exactly the native total and within-cell-type variance because they are permutations of the true pairing. At 1.406 and 2.008 reuse, the inferred arm retained 0.969 and 0.949 of the native within-cell-type variance and 1.012 and 1.027 of the total variance, whereas the random arms retained 0.997 and 0.999 of within-cell-type variance and 0.999 and 1.000 of the total (native values: within-cell-type 0.111, total 0.330; Figure 3D, Supplementary Data 3). Because total variance is the sum of a within-type and a between-type component, an increase in total variance accompanied by a decrease in within-type variance implies that the between-type component rose in the inferred arms. Cell-type proportions were fixed in this BMMC comparison. In longitudinal pAML, both cell-type proportions and mean activity can change between stages, so we prioritized isolating and studying within-cell-type differences in activity for the longitudinal pAML cohort to distinguish activity change from changes in composition. Coupled with the evidence that the random arm showed higher stratum-mean activity correlations, the random arm was chosen for the subsequent analysis.

### Reducing reuse changes longitudinal pAML nominations and generates smaller relative networks

The random within-stratum pairing arm was applied to malignant cells in the longitudinal pAML cohort of Lambo et al. (2023) while minimizing reuse, followed by the same SCENIC+ procedure as before; the resulting corrected arm was compared with the published link arm. The published link arm had reuse ratios of 15.88 and 14.30 in 25 diagnosis and 21 relapse patients, respectively (Figure 4A). The scarcity floors were 1.3625 and 1.4302 (Figure 4A) for diagnosis and relapse, and under constrained reuse, the random within-stratum arm achieved reuse ratios of 1.3625 and 1.4302 in 24 diagnosis and 21 relapse patients. In detail, the corrected arm used 85,643 (diagnosis) and 52,187 (relapse) distinct RNA cells, against 7,772 and 5,427 under the published link construction, and dropped 6,735 of 123,422 (5.5%) and 2,974 of 77,614 (3.8%) ATAC cells (Supplementary Data 4), showing that reuse can be brought to its floor in this cohort.

**Figure 4.**
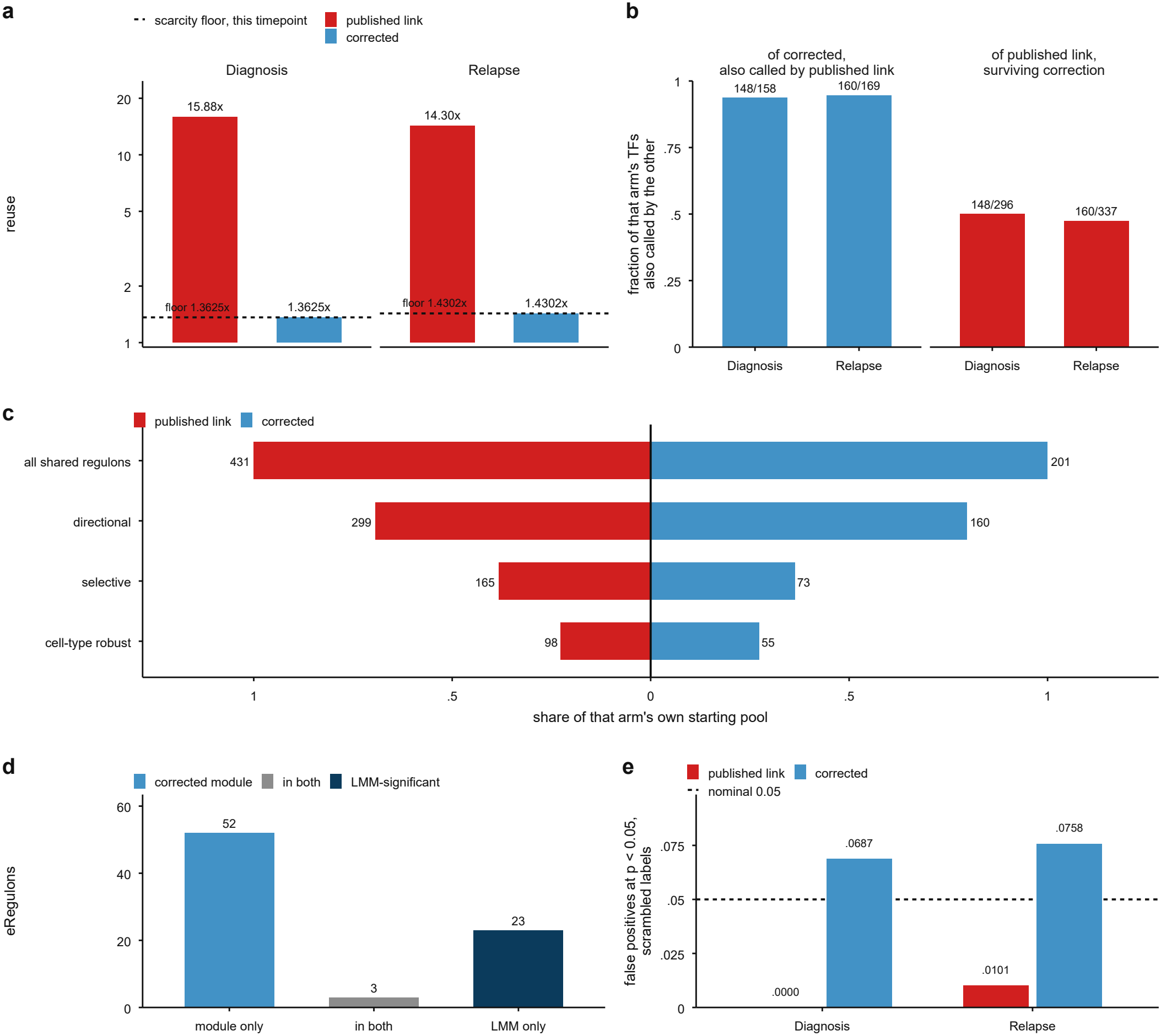
A low-reuse pAML construction changes network membership and longitudinal nominations. **(a)** RNA reuse under the published link and corrected constructions, with stage-specific scarcity floors shown as dashed lines. Panels a and b include 25 diagnosis patients in the published link arm and 24 in the corrected arm, and 21 relapse patients in each arm. **(b)** Directional containment of TF sets: the fraction of corrected-network TFs shared with the published link (left), and the fraction of published link TFs shared with the corrected construction (right). **(c)** Fractions of each arm’s starting shared-eRegulon set retained after one to four cumulative criteria, with counts labelled, for the published link (left) and corrected (right) constructions. **(d)** Overlap of the corrected 55-regulon module with the 26 regulons selected by the random-intercept linear mixed model (LMM). **(e)** Fraction of successful scrambled-stage-label LMM fits with nominal *p <* 0.05, compared with the dashed line at the nominal 0.05 threshold; the six-cell-type analyses included 20 paired patients in the published link arm and 19 in the corrected arm.

In the inferred networks, the corrected arm nominated a substantially smaller set of TFs than the published link. The corrected arm nominated 332 and 352 eRegulons from 158 and 169 TFs at diagnosis and relapse, against 686 and 793 eRegulons from 296 and 337 TFs under the published link arm. Of the corrected-network TFs, 148 of 158 (94%) at diagnosis and 160 of 169 (95%) at relapse were shared with the published link, which corresponded to 50% (148 of 296) and 47% (160 of 337) of the published link TFs.

To prioritize relapse-associated eRegulons in the longitudinal cohort, we applied the four cumulative filters: shared identity, agreement across vocabularies, malignant-versus-healthy direction, and agreement across cell-types (Methods; Figure 4C). The counts were 431, 299, 165 and 98 eRegulons for the published link arm and 201, 160, 73 and 55 for the corrected construction, a smaller list than the published link arm after every filter. The 55 regulons from the corrected arm that survived all four filters correspond to 31 TFs, whereas the 98 regulons of the published link arm correspond to 68 TFs (Figure 4C; Supplementary Data 4).

A random-intercept linear mixed model (LMM) was implemented in parallel to analyze longitudinal activity change for the corrected eRegulons, which identified 26 regulons (17 distinct TFs) under Benjamini-Hochberg (Benjamini and Hochberg, 1995) *q <* 0.05 using both diagnosis and relapse target-set vocabularies. These included three signed regulons shared with the 55-regulon set from the four-tier filter; the two TF sets shared five factors. A permutation diagnostic assessed the calibration of the mixed model (Figure 4E). There were 1,039 successful fits in diagnosis and 1,094 in relapse under the published link arm, and 1,310 and 1,623 under the corrected construction. The fractions with nominal *p <* 0.05 were 0.0000 and 0.0101 for the published link, far below the 0.05 expected under a calibrated test, and 0.0687 and 0.0758 for the corrected construction, above it. Uniformity of the scrambled *p* values was not rejected for the corrected construction at diagnosis (Kolmogorov-Smirnov *p* = 0.13) but rejected at relapse (*p* = 3.1 *×* 10^*−*9^) (Supplementary Data 4). Among successful fits under this diagnostic, which swapped stages independently within patient-cell-type pairs rather than jointly within patients, the published link construction showed fewer nominal rejections than expected and the corrected construction showed an excess.

### The 55-regulon candidate set has external expression-score support and structured biological annotations

To evaluate the expression-score support and biological profile of the filter-nominated set of 55 regulons corresponding to 31 transcription factors, we asked whether the direction of activity change in the 19 paired pediatric patients was preserved in an independent dataset by analyzing 59 adult patients with paired diagnosis and relapse specimens (GSE327386). Each regulon was scored with AUCell using both target-set vocabularies, and its scores were oriented by the pediatric effect (30 positive and 25 negative members under both vocabularies) (Supplementary Data 5). At the level of single regulons, the mean oriented change across the 59 patients was positive for 54 of 55 regulons under the diagnosis vocabulary and 53 of 55 under the relapse vocabulary, and for 52 of 55 under both (Figure 5A). The exceptions were PBX3 direct -/+ at diagnosis (*−*0.0098) and CEBPA direct -/+ (*−*0.050) and KLF10 direct -/- (*−*0.0019) at relapse; the largest effect was ERG direct -/- (+0.148 and +0.119). Per-regulon paired Wilcoxon tests, uncorrected for multiple testing, gave *p <* 0.05 for 52 and 50 regulons.

**Figure 5.**
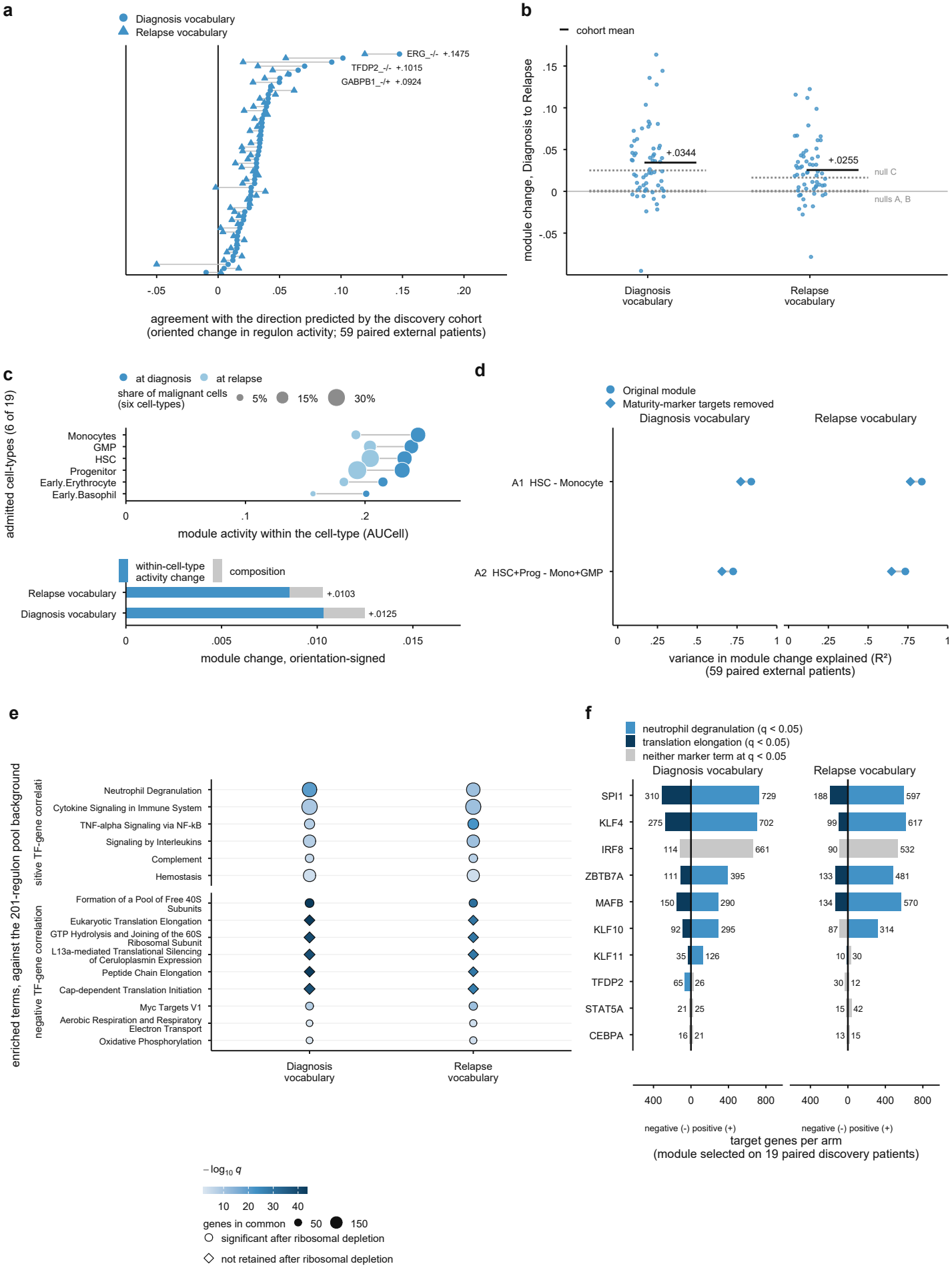
External expression-score evidence and functional annotations of the 55-regulon candidate module. **(a, b, d)** concern the adult AML expression data (GSE327386); **(c**,**e**,**f)** concern the pediatric discovery data. **(a)** Mean per-regulon changes oriented to the pediatric discovery direction, using diagnosis-derived and relapse-derived target vocabularies, with positive values indicating directional pediatric-adult agreement. **(b)** Patient-level oriented module changes, with cohort means shown as black segments. Dotted lines show the means of three null distributions: patient sign flips (A), size-matched random target gene sets (B), and random sets of 55 regulons from the 201-regulon background (C). **(c)** Upper: secondary descriptive display of pooled raw, uncentered and unoriented module activity, with cell shares calculated across patients within the six malignant cell-types at each stage; lower: the primary patient-level oriented analysis, decomposing total change into within-cell-type activity change at fixed diagnosis composition and an activity change attributable to cell-type composition. **(d)** Ordinary least-squares *R*^2^ for module change regressed on changes in two maturity axes; circles show the original module, and diamonds the recalculated module after overlapping markers were removed from regulon targets, with the axes unchanged. Intercepts were indistinguishable from zero for both score constructions. **(e)** Selected GO, Reactome and Hallmark terms enriched under both vocabularies in pooled TF-gene-positive and TF-gene-negative target sets, relative to a background of the target union of the 201 shared regulons. Color indicates *−* log_10_(*q*) and point size the number of overlapping targets. Circles mark terms significant in both vocabularies after ribosomal depletion; diamonds mark terms that lost significance or test eligibility. **(f)** Target counts for TFs with both correlation signs, classified by enrichment for neutrophil degranulation and eukaryotic translation elongation; when both were enriched, the smaller *q* value determined the color.

After the 55 regulons were combined into a module, the per-patient change had a mean +0.0344 (median 0.0264; 49 of 59 patients positive; paired Wilcoxon *p* = 9.1 *×* 10^*−*8^) under the diagnosis vocabulary and +0.0255 (median 0.0214; 47 of 59 positive; *p* = 3.8 *×* 10^*−*7^) under the relapse vocabulary (Figure 5B). The positive module change was retained with singscore-based scoring (mean changes of +0.0203 and +0.0181 under the diagnosis and relapse vocabularies, respectively) and mean standardized-expression scoring (+0.2283 and +0.1900; all paired Wilcoxon *p <* 5 *×* 10^*−*6^).

To calibrate our findings, we designed three null benchmarks that could address different questions: null A tested whether the mean diagnosis-to-relapse change differed from zero, null B tested whether the identified targets gave a stronger signal than size-matched random gene sets, and null C tested whether the chosen 55-regulon module had a stronger signal than random oriented modules of the same size from the same network (Methods). Null A centered on *−*0.0002 (SD 0.0073) at diagnosis and *−*0.0001 (SD 0.0057) at relapse, null B centered on +0.0008 (SD 0.0004) at diagnosis and +0.0006 (SD 0.0004) at relapse, and null C centered on +0.0250 (SD 0.0024) at diagnosis and +0.0164 (SD 0.0022) at relapse (Figure 5B; Supplementary Data 5). Under both vocabularies, no null A draw had an absolute statistic at least as large as the observed statistic, and no null B or C draw equaled or exceeded the observed module change. The empirical p-values were therefore 1*/*2001 *≈* 0.0005 for all three comparisons, using a two-sided test for null A and upper-tail tests for nulls B and C. However, null C shows that most of the oriented movement is shared with oriented subsets of the same universe; the observed means exceed its mean by about 0.009 under both vocabularies, compared with gains over nulls A and B of 0.035 and 0.034 at diagnosis and 0.026 and 0.025 at relapse, respectively.

Two possible processes can contribute to the observed longitudinal activity change of the module: a change in within-cell-type activity and a change in cell-type composition between diagnosis and relapse (Figure 5C). To separate the former from the latter, the pediatric discovery cohort was analyzed with restriction to the six eligible cell-types of the 19 present. CLP met eligibility in the corrected construction but not the published link; therefore, a seven-cell-type sensitivity analysis was performed, with the conclusions largely unchanged (Supplementary Data 6).

In the secondary descriptive display pooled over patients and the six types, raw module AUCell scores, without centering or orientation and using each stage’s own vocabulary, had cell-type means at diagnosis between 0.201 and 0.244 and were lower at relapse in each type (by 0.029 to 0.052); the share of monocytes fell from 0.222 to 0.085 while that of HSCs rose from 0.215 to 0.314 (Figure 5C; Supplementary Data 5). Applying the relapse cell-type composition to the diagnosis cell-type activity profile changed the pooled module mean by *−*0.0014. In the primary per-patient oriented analysis, with diagnosis-composition weights and oriented, offset-centered scores, the mean total oriented module change was +0.0125 (diagnosis vocabulary) and +0.0103 (relapse vocabulary), of which +0.0103 and +0.0086 were attributable to within-cell-type activity change (paired Wilcoxon *p* = 0.0012 and 0.0014, *n* = 19) and +0.0021 and +0.0017 to the residual composition component (*p* = 0.42 for both) (Supplementary Data 6). The share of the activity change attributed to cell-type composition was therefore 0.17 under both vocabularies. The secondary unoriented analysis showed mean total changes near zero under both vocabularies (Supplementary Data 6).

Relapse leukemia has been reported to shift toward a more primitive, stem-like cell state (Lambo et al., 2023), and the cell-type shares in this cohort change in the same direction (Figure 5C). Because the oriented, centered 55-regulon module score also increases at relapse, this change could also reflect shifts in differentiation state. Therefore, we wanted to understand how much of the module change in the external cohort could be accounted for by two axes composed of cell-type markers, representative of maturity, from Lambo et al. (2023). Because our module’s target genes overlap those markers, we excluded the overlapping genes from the module’s target union while retaining the intact axes as a secondary analysis. As expected, the relapse samples in general scored higher on both axes than diagnosis samples, by 0.203 (*p* = 6.8 *×* 10^*−*8^; 83% of patients positive) and 0.135 (*p* = 3.4 *×* 10^*−*7^; 78%), confirming a shift toward the primitive end in this cohort (Figure 5D).

This shift is similarly reflected by the oriented module activity score. When regressing the module score change on the axis score change, we found that the full axes explained 73-84% of between-patient variance in the module score change (*R*^2^ = 0.839 and 0.837 for the first axis, 0.726 and 0.734 for the second, diagnosis and relapse vocabularies; Figure 5D), and the intercept, estimating module change at zero axis change, was indistinguishable from zero in all four axis-vocabulary combinations (intercepts between *−*0.0025 and +0.0038; *p ≥* 0.33). However, 1.34% *−* 2.41% of the module targets, or 76.3% *−* 78.1% of the maturity axis genes, are shared (Supplementary Data 5). Upon removal of those overlapping genes from the module’s target union, module changes remained positive (paired Wilcoxon *p <* 1.9 *×* 10^*−*6^ for all four comparisons), and the two axes respectively explained 76.6% *−* 77.3% and 64.7% *−* 65.5% of between-patient variance in module changes (Figure 5D).

To understand the biological relevance of the nominated regulons, we separated them by sign: because SCENIC+ assigns one sign per TF-gene pair, a TF’s positive-sign and negative-sign target sets are disjoint. Of the 55 regulons, 32 carry a positive and 23 a negative TF-gene correlation sign (a split that differs from the pediatric orientation split of 30 and 25; Supplementary Data 5). When the targets of the 32 positive-sign and 23 negative-sign regulons were pooled separately and compared against the shared-regulon background (5,969 genes at diagnosis, 6,767 at relapse), 108 GO, Reactome and Hallmark terms were significant at FDR *q <* 0.05 under both vocabularies for the positive-sign target union and 55 for the negative-sign target union (Figure 5E; Supplementary Data 5). Neutrophil degranulation was among the most enriched terms in positive-sign targets (239 of 2,644 genes at diagnosis, odds ratio 3.2, *q* = 5.6 *×* 10^*−*21^) and eukaryotic translation elongation among negative-sign targets (77 of 1,060 genes, odds ratio 34.9, *q* = 2.6 *×* 10^*−*44^). After removing 167 ribosomal protein genes from foreground and background, 105 of the 108 positive-sign terms and 4 of the 55 negative-sign terms (free 40S subunit pool, Myc targets, aerobic respiration, oxidative phosphorylation) remained significant under both vocabularies, showing that the translation signal on the negative side is carried largely by ribosomal protein genes.

Then, the individual TFs and their signed regulons were examined. Ten of 31 TFs have regulons of both signs. For example, the 1,039 targets of SPI1 at diagnosis divide into 729 in the positive-sign arm and 310 in the negative-sign arm (Figure 5F). When the target sets of each TF were separated by regulon sign, positive-sign target sets of six TFs at diagnosis (KLF10, KLF11, KLF4, MAFB, SPI1, ZBTB7A) were enriched for neutrophil degranulation and their negative-sign arms for eukaryotic translation elongation (both *q <* 0.05); at relapse the same pattern held for the positive arms of five and the negative arms of five TFs (Figure 5F).

Finally, omitting each of the 19 pediatric patients in turn and repeating the last three nomination criteria showed that membership varies more than the aggregate effect (Supplementary Figure S1). The new sets contained 43 to 60 regulons, retained from 39 to 53 of the original 55 and had Jaccard overlap 0.61 to 0.90 with it; 26 regulons were selected in every omission and 29 in at least 18 of 19 omissions, whereas the least stable (EP300_direct_-/-) was selected in 2 omissions (Supplementary Data 6). Fixing or recomputing cell-type eligibility gave identical results. With the 55 regulons and their orientations fixed, omitting any one of the 59 adult AML patients left the mean change between 0.0321 and 0.0366 (diagnosis vocabulary) and between 0.0238 and 0.0273 (relapse vocabulary), always with *p ≤* 6.3 *×* 10^*−*7^ (Supplementary Figure S2); omitting any discovery (pAML) patient left the within-cell-type component positive (0.0088 to 0.0117 and 0.0075 to 0.0096), while the composition component ranged from *−*0.00007 to +0.0042 and changed sign. Re-selecting and re-orienting within each pediatric training fold showed that the external mean remained positive (0.0265 to 0.0368 and 0.0197 to 0.0278).

## Discussion

In this study, we found that established computational pseudo-multiome pairing strategies diverge in their SCENIC+-predicted regulatory networks in the context of pAML and used two same-cell, blood-based cohorts to understand the impact of RNA-ATAC partnering on the downstream inferred GRNs. High concordance in RNA-derived, cell-type activity profiles can coexist with substantially different inferred regulatory targets, and improved recovery of the correct RNA partner did not consistently translate into greater downstream network agreement. Inference-based RNA assignments preserve less within-cell-type AUCell variation as reuse increases, accompanied by a declining relative advantage over reuse-matched random assignments in downstream network agreement. Applying a low-reuse pairing strategy to longitudinal pAML resulted in the nomination of a substantially different set of relapse-associated regulons, and the resulting 55-eRegulon candidate set exhibits directionally concordant expression-score changes in an independent adult AML cohort, while analysis of the pediatric cohort allows within-cell-type activity changes to be quantified separately from changes in cell-type composition. AUCell scores use RNA expression alone, and both constructions inherit cell-type labels from the same RNA data. The moderate correlations obtained with matched random gene sets therefore suggest that shared cell-identity structure contributes to activity agreement despite divergent target sets.

In particular, we observed the sensitivity of the inferred GRN to RNA reuse, and a possible explanation is that repeated assignments of RNA profiles led to disproportionate over-representation of certain transcriptomes while excluding others, potentially altering the expression distributions and statistical relationships that SCENIC+ relies on for regulatory network inference. We hypothesize that within the scope of our blood- and bone-marrow-based benchmarks, inference-based approaches may be preferentially selecting RNA profiles with particular expression characteristics because assignments are determined by cross-modal similarity, whereas random pairing samples RNA profiles uniformly within eligible strata, reducing this likelihood of systematically over-representing particular expression states. In our controlled BMMC comparisons, where we evaluated agreement with a reference network at three reuse ratios, within-cell-type variance declined across the three tested reuse levels for the inference-based pairing strategy; at RNA reuse ratios of 1.406 and 2.008, inference-based pairing retained 96.9% and 94.9%, compared with 99.7% and 99.9% under reuse-matched random pairing (Figure 3D). This was accompanied by a reversal in relative network agreement: inference-based pairing outperformed random pairing in all seven evaluated metrics without reuse, but underperformed across all seven at a reuse ratio of 2.008 (Figure 3B). Moreover, inference-based pairing showed lower agreement with native donor-stratum mean activity profiles than random pairing at both reuse levels (0.952 versus 0.976 and 0.900 versus 0.929; Figure 3C). However, though we provide a possible explanation for these co-occurring patterns, we cannot establish that the observed changes in AUCell variance directly cause the differences in inferred regulatory networks.

Upon minimizing reuse within Lambo et al. (2023)’s longitudinal pAML context and applying within-stratum, random RNA-ATAC matching, we found that the GRN size, compared to that of the published link with unrestricted reuse, was substantially smaller (332 versus 686 eRegulons at diagnosis and 352 versus 793 at relapse; Supplementary Data 4). The nominated 55-regulon module that passed all four filtering criteria showed directionally concordant expression-score changes in the 59-patient adult AML cohort; however, random subsets drawn from the predicted eRegulon background also showed positively oriented changes (null C; Figure 5B). The selected module exceeded this null, but much of its observed shift was shared with other oriented regulon subsets.

Additionally, we must place the 55-regulon signature in the context of AML biology. Lambo et al. (2023) have shown that malignant cells shift towards a more progenitor-like and primitive state and described changes in lineage priming within HSPC-like malignant populations. Our analysis extends their observations by separately quantifying the contributions of cell-type composition and within-cell-type activity to our nominated module’s longitudinal change. We found that about 17% of the primary oriented module change across the six eligible malignant cell-types could be attributed to differences in composition, with the remainder reflecting within-type change. These within-type changes may still reflect differentiation, since cells can move along a continuous maturation trajectory while retaining the same cell-type label, and the maturity-axis analysis showed that module-score changes remained associated with changes in the intact axes after shared markers were removed from the regulon targets. Therefore, our findings are consistent with broader changes in malignant differentiation state, and we do not claim that we established a relapse-specific regulatory process independent of maturation.

Among the target genes of the nominated regulons, the targets positively correlated with their TFs were enriched for neutrophil degranulation, while the negatively correlated genes were enriched for eukaryotic translation elongation. Enrichment for neutrophil degranulation may reflect myeloid and immune-associated expression programs. Prior single-cell studies have described changes in myeloid differentiation and lineage-associated programs in pAML (Lambo et al., 2023), while differentiated monocyte-like AML cells have been shown to express immunomodulatory genes and suppress T-cell activation in vitro (van Galen et al., 2019). Gene set enrichment alone, however, cannot establish that malignant cells in pAML performed neutrophil degranulation, or that the nominated regulons directly activate this process. On the other hand, protein synthesis and metabolic adaptation are relevant to AML therapy resistance, as illustrated by experimental studies of OGFOD1-dependent translation and oxidative metabolism in chemoresistant AML (Mayerhofer et al., 2025; Farge et al., 2017). However, most negative-sign terms were no longer enriched after ribosomal protein genes were removed from both foreground and background, showing that their enrichment depended largely on ribosomal gene membership and could not establish altered translational activity in pAML relapse. Finally, TF-gene signs describe expression correlations within the chromatin-supported networks and should not be interpreted as experimentally established activation or repression.

Our work should also be considered in the context of prior projects characterizing computational pairing for multiome-inferred GRNs. GRETA demonstrated that inferred network relationships can vary considerably across inference procedures and that reconstructing RNA-ATAC correspondence from originally paired measurements can produce networks that differ from those obtained using native pairing (Badia-i Mompel et al., 2024). BEAR-GRN subsequently evaluated multiple GRN inference algorithms against experimental regulatory benchmarks in ChIP-seq and examined cross-modal correspondence (Karamveer et al., 2026). Our work intentionally studied alternative pairing strategies at varying reuse, including a fixed-multiplicity comparison between random and inference-based approaches. The SCENIC+ paper itself recommended using random within-cell-type metacell aggregation, and metacell-based pseudo-multiome construction has been used across studies spanning a variety of life science domains (Lorenzi et al., 2026; Xu et al., 2025; Planell et al., 2025; Murtuza Baker et al., 2025; Whittle et al., 2026; Akimov et al., 2024; Bhatia et al., 2023; Bravo Gonzalez-Blas et al., 2023). Although these studies provide important biological insights, we did not identify explicit quantification of realized RNA reuse or controlled reuse sensitivity analyses in the main Methods examined. Furthermore, our results have shown that within the PBMC and BMMC benchmarks, metacell aggregation showed lower network agreement than the inferred and random within-stratum one-to-one constructions at all five evaluated levels. Therefore, while we do not intend to invalidate the results of these prior works, our observation should motivate more complete reporting of the inferred network’s sensitivity to input construction, such as RNA profile reuse and alternative pairing strategies.

Several limitations constrain the generalizability of our findings. We only evaluated SCENIC+ as the GRN inference framework and held it constant in order to isolate the impact of alternative input constructions, but we have not shown whether these observations would hold using different regression models, chromatin integration strategies or regulatory network representations. Second, although the PBMC and BMMC datasets provided same-cell RNA-ATAC correspondence in hematopoietic cells, neither fully represents the genetic heterogeneity, clonal architecture, differentiation or malignant nature of AML. Finally, our “reference network” itself is a computationally derived network, applying SCENIC+ to the native RNA-ATAC pairing and not experimentally determined or biologically validated ground truth. Agreement with these networks must therefore be distinguished from accurate recovery of TF occupancy, enhancer-target relationships or functional regulatory dependencies.

Given that the initial scope did not include the low-reuse construction, the published link and the low-reuse constructions were not developed in parallel and differed not only in RNA multiplicity but also in the eligibility restrictions applied to cells and patient-stage-cell-type strata. Therefore, the change to the nominated pAML network cannot be attributed to reduced reuse alone. Additionally, although adult AML expression data supported the direction of the aggregate signature, bulk RNA measurements cannot provide cell-type-specific validation for the evaluated malignant cell-types, or serve as biological validation of the enhancer-linked targets.

Finally, the published RNA-ATAC links from Lambo et al. (2023) were used in their original integration and regulatory analyses, whereas their use as inputs to SCENIC+ was introduced in the present study. In fact, Lambo et al. examined chromatin accessibility, motif activity, lineage priming and regulatory relationships, but did not report the signed SCENIC+ eRegulons evaluated in our study. Our findings therefore concern the behavior of that deposited integration when used as input to a different downstream inference workflow, and should not be interpreted as questioning the original study’s biological conclusions.

Given these limitations, future work should establish whether the observed impact of pairing construction on network inference extends to ChIP-seq and biologically validated experimental data, other GRN-prediction methods, datasets and biological contexts. Testing whether altered expression relationships contribute to reuse-associated network differences could help improve pairing strategies. For the nominated pAML regulators, targeted experiments, such as TF perturbations coupled with transcriptomic readouts (Perturb-seq) and orthogonal evidence of candidate enhancer occupancy or activity, will be needed to determine whether each regulator contributes to relapse-associated pathology or whether its activity change is a downstream consequence of that pathology. Our nominated regulons therefore should be regarded as hypothetical candidates, awaiting experimental validation, rather than therapeutic targets.

## Conclusion

Through re-analysis of longitudinal pediatric acute myeloid leukemia data using SCENIC+ as the GRN inference method, we uncovered that established single-cell RNA-ATAC pairing strategies generate divergent downstream networks. Through multi-level benchmarking on blood- and marrow-derived, same-cell multiome data, we found that improved recovery of native RNA-ATAC partners did not consistently translate to greater agreement with native-pairing reference networks, while the repeated use of RNA profiles for pairing was associated with changes in inferred network structure and agreement with reference networks. Applying a low-reuse construction to longitudinal pAML further showed that nominated regulatory hypotheses are sensitive to input construction. Although these findings remain specific to the evaluated datasets, their tissue contexts, and the SCENIC+ workflow, they highlight the importance of assessing and reporting RNA reuse, transcriptomic representation and downstream network sensitivity when integrating separately measured modalities.

### Key Points

- Different computational RNA-ATAC pairing strategies can yield highly concordant activity profiles while producing discordant SCENIC+ downstream target sets.
- Better preservation of exact-partner assignment does not always lead to better preservation of the downstream predicted network.
- At matched RNA reuse multiplicities, inference-based pairing loses its relative network-agreement advantage over random pairing as reuse increases, accompanied by reduced within-cell-type AUCell variation.
- Applying a low-reuse pairing construction to longitudinal pediatric AML substantially changed inferred networks and nominated 55 relapse-associated eRegulons, whose expression-score changes showed directional agreement in a 59-patient adult AML cohort.

## Supporting information

All supplementary data and figures associated with the manuscript

## Data and Code availability

This study did not generate any new experimental data. The supplementary data and analysis code are deposited at https://github.com/czbw/RNA-profile-selection-and-reuse-in-pseudo-multiome-construction-influence-downstream-GRN-inference. All processed data beyond the supplementary files and analysis code are available from the corresponding author upon request.

## Acknowledgments

OpenAI’s ChatGPT (6-Astra) was used to assist with script development and to improve the language and grammar of the manuscript. All AI-assisted code and text were reviewed and revised by the authors, who are responsible for the final content.

