## Supplementary material for "Single-cell RNA-seq pairing with ATAC-seq in computational multiomic analysis shapes inferred gene regulatory networks and longitudinal AML interpretation": All supplementary data and figures associated with the manuscript: README.txt

Supplementary Data 6. Pediatric decomposition and sensitivity analyses

CSV tables contain the detailed results. The Excel workbook presents selected tables for reading.
The table index identifies source files and selection rules. Source files are preserved under source data/.
source_row refers to the original CSV record, including its header. Blank values are missing or not computed, not zero.
No network inference or statistical tests were rerun during curation. All selections retain nonsignificant results.

Tables:
module_decomposition.csv - Pediatric module decomposition; oriented centered scores are primary (Figure 5C).
patient_decomposition.csv - Patient-level total, within-cell-type and composition components.
regulon_decomposition.csv - Per-regulon pediatric decomposition and statistical comparisons.
clp_sensitivity_summary.csv - Seven-cell-type sensitivity including CLP.
clp_candidate_criteria.csv - CLP sensitivity results.
clp_regulon_decomposition.csv - CLP sensitivity results.
clp_adult_patient_changes.csv - CLP sensitivity results.
clp_adult_scores.csv - Adult score and null summaries for the CLP sensitivity.
clp_fixed_module_adult_scores.csv - Adult score and null summaries for the CLP sensitivity.
patient_omission\all_candidate_fold_decisions.csv - Patient-omission results (Supplementary Figures S1,S2).
patient_omission\baseline_rebuilt_nomination.csv - Patient-omission results (Supplementary Figures S1,S2).
patient_omission\external_sample_pairs.csv - Patient-omission results (Supplementary Figures S1,S2).
patient_omission\fixed_module_patient_deltas.csv - Patient-omission results (Supplementary Figures S1,S2).
patient_omission\fixed_module_patient_influence.csv - Patient-omission results (Supplementary Figures S1,S2).
patient_omission\nomination_by_omitted_patient.csv - Patient-omission results (Supplementary Figures S1,S2).
patient_omission\regulon_selection_frequency.csv - Patient-omission results (Supplementary Figures S1,S2).
patient_omission\reselected_module_scores.csv - Patient-omission results (Supplementary Figures S1,S2).

Definitions

oriented_offsetcentred is the primary score scale. offsetcentred is the secondary
unoriented centered scale. raw is an additional uncentered, unoriented scale.
Total change equals within-cell-type change at diagnosis composition plus the residual
composition component. The composition share can be unstable when total change is near zero.
Source columns containing rewiring denote within-cell-type activity change, not network edges.
Patient-omission analyses condition on the inferred networks and do not refit them.

Empirical null tests were corrected on 24 November 2026. Null A is two-sided about zero;
nulls B and C are upper-tail comparisons of oriented module change with the corresponding
random-target and random-module distributions. The original scores, pools and random seeds
were retained. All p values remained unchanged. alternative=greater denotes the upper tail,
and n_extreme is the number of qualifying draws before the plus-one correction. Draw-level
statistics are supplied in source data alongside the corrected JSON reports.
