## Supplementary material for "Single-cell RNA-seq pairing with ATAC-seq in computational multiomic analysis shapes inferred gene regulatory networks and longitudinal AML interpretation": All supplementary data and figures associated with the manuscript: supplementary_methods.pdf


### Supplementary Methods S1. Dataset processing and pediatric assignment checks

The pAML RNA and ATAC resources contained 75 libraries and 64 samples, respectively, with 21 deposited cell-type labels. Before exclusions for the corrected construction, malignant ATAC counts were 123,422 at diagnosis and 77,614 at relapse. The eligible malignant RNA pool comprised 220,149 diagnosis and relapse cells from 51 libraries. Exclusion of strata without eligible RNA and of AML7_DX removed 6,735 diagnosis and 2,974 relapse ATAC cells. Healthy cells were paired using 18,910 normal RNA profiles at diagnosis and 35,170 at relapse. Assignment tables were checked to confirm exactly one RNA partner per retained ATAC cell, the presence of every partner in the RNA table, and agreement in patient, stage and cell-type. The published link construction used the deposited RNA barcode, library and integration confidence. Pediatric metacell construction yielded 42,622 metacells from 16 cell-types at diagnosis and 27,766 from 15 cell-types at relapse.

The PBMC input contained 11,909 cells. RNA filters retained cells with 200 to 6,000 detected genes and at most 30% mitochondrial counts, and genes detected in at least three cells; 11,799 cells remained. ArchR [Granja et al., 2021] retained ATAC cells with transcription start site enrichment of at least 4 and at least 2,000 fragments (11,118 cells). The intersection contained 10,925 cells. In Scanpy [Wolf et al., 2018], RNA counts were normalized to $10^4$ per cell and log transformed, and the 2,000 most variable genes were scaled with clipping at 10. Principal component analysis and a 15-neighbor graph were followed by Leiden clustering [Traag et al., 2019] at resolution 1.0 and seed 555. Each cluster was annotated using its best-matching canonical marker panel. BMMC contained 13,431 genes and 116,490 deposited consensus peaks, with annotations for four sites and 13 batches in addition to cell-type and donor. The adult bulk matrix contained 23,250 genes across 118 patient specimens and eight normal samples.

### Supplementary Methods S2. Embeddings and constrained matching

For BMMC inference, RNA counts and the deposited ATAC gene-activity matrix (19,039 genes) were restricted to 11,461 shared genes, normalized to $10^4$ counts per cell and log transformed. The 2,000 genes with the highest variance in normalized RNA were retained. Each modality was scaled using its own mean and standard deviation and clipped at $\pm 10$. CCA embeddings were obtained as the top 50 singular vectors of the cross-product matrix using matrix-free truncated singular value decomposition in SciPy [Virtanen et al., 2020], with seed 555. Euclidean distances were calculated after L2 normalization. PBMC inference with reuse used the ArchR gene score matrix and iterative latent semantic indexing reduction with gene-integration defaults (ArchR 1.0.3, Seurat 5.5.1); 11,118 ATAC cells were assigned to 1,824 distinct RNA cells.

For BMMC one-to-one matching, candidate edges connected each ATAC cell to its 100 nearest RNA cells and each RNA cell to its 15 nearest ATAC cells. Minimum-cost matching was performed with SciPy's `min_weight_full_bipartite_matching`. The candidate-neighbor counts could be doubled successively, up to eight-fold, if a perfect matching was unavailable; this expansion was not needed. Within-stratum matching was solved separately for each of 190 strata, with a 90-second time limit. After the solver exceeded the time limit, costs were rescaled in one stratum and quantized to a $10^9$ grid in another. PBMC within-subcluster matching used 240 forward and 12 reverse neighbors.

Capacity-constrained matching represented RNA cell $j$ by $c_j$ copies in the cost matrix; matched copies were mapped back to the original profile. After a seeded permutation within each stratum, the first $\mathrm{round}(fn_R)$ profiles were assigned $c_j = 2$, and the remainder $c_j = 1$. The fractions tested were 0.2, 0.3, 0.4, 0.5, 0.6, 0.7, 0.8 and 1.0, yielding realized reuse from 1.16 to 1.59. At reuse 1.000, 1.406 and 2.008, the arms used 69,249, 49,262 and 34,488 distinct RNA profiles, respectively. Maximum multiplicity was two at 1.406 and 80 at 2.008. Inferred and random arms at 1.406 shared 35,005 RNA profiles. The two-sample Kolmogorov-Smirnov distance between their multiplicity distributions was zero in every stratum at the matched non-unit reuse levels.

### Supplementary Methods S3. Chromatin processing and software environment

MACS3 peak calling used paired-end input, $q < 0.05$, shift 73, extension 146 bp, retained duplicates, no model building and summit calling. Merging yielded 624,963 consensus regions at pAML diagnosis and 587,940 at relapse. Collapsed-Gibbs topic models were fitted with 2, 5, 10, 15, 20, 25, 30, 40 and 50 topics, $\alpha = 50$, $\eta = 0.1$ and seed 555; pediatric AML and BMMC used 500 iterations and PBMC 150. Otsu-binarized topics and cell-type DARs were restricted to the cisTarget universe of 1,837,304 regions, retaining sets with at least 20 regions for topics or five for DARs. BMMC yielded a 50-topic model with 50 topic and 22 DAR sets. Motif enrichment used the hg38 SCREEN v10 clustered region-motif rankings and v10nr_clust motif annotation.

SCENIC+ paired objects used processed expression rather than raw counts. The gene search space had a 10-bp promoter extension in addition to the 150-kb upstream and downstream limits. Direct cistromes were used for eRegulon assembly. Chromatin and SCENIC+ analyses were run on a computing cluster in an Apptainer container with SCENIC+ 1.0a2, pycisTopic 2.0a0, pycisTarget 1.1, pySCENIC 0.12.1, ctxcore 0.2.0, MACS3 3.0.4 and Python 3.11.8. Jobs used 16 to 40 CPUs and up to 2.4 TB of memory. Downstream analyses used Python with NumPy, pandas, SciPy [Virtanen et al., 2020], statsmodels and scikit-learn, and R for figures.

### Supplementary Methods S4. Activity controls and benchmark estimators

Published link versus metacell activity comparisons included 15 cell-types at diagnosis and 14 at relapse. Random target sets were matched to each eRegulon's gene counts across 21 expression bins: one for genes with zero mean expression and 20 quantile bins for the remainder. The AUCell reimplementation used for these controls reproduced stored cell-type profiles with median correlation of at least 0.998.

The native networks comprised 245 eRegulons for 111 TFs in PBMC and 221 eRegulons for 154 TFs in BMMC, with 137,189 and 177,115 triplets, respectively. The native cell-level L1 candidate universe comprised 363,742 region-gene pairs in BMMC and 1,630,166 in PBMC. Spearman comparisons excluded undefined correlation coefficients; effective pair counts are recorded with each arm in Supplementary Data 2. Per-cell activity agreement included 16 PBMC subclusters and 22 BMMC cell-types. The PBMC activity population first excluded subclusters with fewer than 50 cells, leaving 10,881 cells; the correlation routine subsequently required at least 20 observations per cell-type. For the nearest-neighbor comparator, the 50-dimensional RNA embedding was computed from 2,000 highly variable genes in log-normalized counts, z-scored and clipped at $\pm 10$, using randomized singular value decomposition. The resulting RNA reuse was 2.08 in PBMC and 1.98 in BMMC. The group-mean estimator correlated mean arm and reference activities across cell-types; within-stratum permutations preserve these means.

Matched-reuse stratum-mean agreement included 19 cell-types and 167 donor-cell-type strata, and the median was taken over 19 by 221 correlations. For the activity matrix $Y$ of 221 regulons by 69,249 assigned

RNA profiles, total variance was $\sum_r \mathrm{Var}(Y_r)$, using population variances. Within-cell-type variance was

$$\sum_r \frac{1}{n} \sum_c \left(Y_{rc} - \bar{Y}_{r,t(c)}\right)^2,$$

where $t(c)$ is the cell-type of cell $c$. Native total and within-cell-type variances were 0.330 and 0.111. Within-stratum one-to-one assignment preserves both values. A second SCENIC+ run on identical PBMC input repeated region-gene, TF-gene, eRegulon and AUCell steps and reproduced every comparison level with Jaccard index 1.0.

### Supplementary Methods S5. Longitudinal eligibility and mixed-model diagnostic

The corrected malignant paired units covered 11 cell-types. Seven had paired units from at least five patients: GMP, HSC, progenitor, monocytes, Early.Erythrocyte, Early.Basophil and CLP. The primary patient-level effects and cell-type consistency criterion used the first six, whereas the malignant-versus-healthy comparison used all seven eligible malignant types. Healthy-cell analysis comprised 105 paired units from 20 patients and 15 cell-types; its criterion included the eight types with at least five paired patients: B cell, CD4 memory, CD4 naive, CD8 effector, CD8 memory, CD8 naive, late erythrocyte and NK. Only patients represented in both malignant and healthy compartments contributed to their comparison. The nomination criteria retained 201, 160, 73 and 55 regulons successively in the corrected arm, and 431, 299, 165 and 98 in the published link arm.

Mixed models were fitted with statsmodels MixedLM using restricted maximum likelihood, L-BFGS and 200 iterations. The significance of the stage coefficient was assessed by a Wald test. For the corrected arm, models were fitted for 249 regulons under the diagnosis vocabulary and 281 under relapse, with 136 fitted under both. The permutation diagnostic used seed 555 and included successful fits when calculating nominal rejection fractions and testing the uniformity of permuted $p$ values. Fits that raised exceptions or had a missing or nonfinite stage coefficient, a nonfinite standard error, or a zero standard error were excluded. The optimizer convergence flag was not used as an additional filter; successful fits here therefore denote returned estimates meeting these checks, not separately verified convergence.

The seven-cell-type sensitivity analysis included CLP and required direction agreement in at least five of seven types, yielding 52 regulons. Composition decomposition was repeated for this module and the original 55-regulon module, and both were scored in the adult cohort.

Patient-omission analyses retained the inferred networks and activity panels. Each pediatric patient was removed from both stages and from malignant and healthy cells; directional agreement, malignant-versus-healthy selectivity, cell-type consistency and orientations were recalculated for the fixed 201-regulon candidate background. Cell-type eligibility was either fixed or recomputed. Reselected sets were scored in the omitted patient and adult cohort. Separate influence analyses omitted one patient while holding the original 55 members and their signs fixed. These conditional analyses do not refit networks or provide independent validation of target inference (Supplementary Data 6; Supplementary Figures S1 and S2).

### Supplementary Methods S6. Adult scores and null distributions

The primary adult module score used the fixed pediatric orientations; the alternative scoring methods below retained those directions. Genes were ranked by descending count within each adult sample after shuffling gene order with seed 555; ties retained the shuffled order. AUCell was computed with ctxcore [Van de Sande et al., 2020] over 1,162 of 23,250 genes. Of the 55 regulons, 30 had positive and 25 had negative pediatric orientations, identical under both vocabularies. The alternative scores were a rank-normalized score following singscore and mean standardized expression. For a target set with $k$ detected genes among $N$ ranked genes, the singscore-based value was $(\bar{r}-(k+1)/2)/(N-(k-1)/2-(k+1)/2)$, using ascending within-sample ranks $r$ so that larger ranks indicate higher expression. For mean standardized expression, each gene's expression was standardized across samples using its mean and sample standard deviation, and target-gene standardized values were averaged. Zero-variance genes were excluded from the mean. These scores were centered over the same 201-regulon background, oriented by the fixed pediatric signs and averaged over the same 55 members. Their patient-level changes and paired tests are recorded in Supplementary Data 5.

Null A applied independent random signs to patient changes using seed 555. For null B (seed 556), size-matched target sets were drawn from 20,054 genes detected in at least 10% of adult samples. A vectorized scorer reproduced ctxcore scores exactly on random gene sets. For each module draw, one of 200 pre-scored random sets was selected per regulon. Oriented scores were averaged across regulons, and the observed change in the centering offset, multiplied by mean orientation, was subtracted. Null C (seed 557) sampled 55 regulons without replacement from the 201-regulon background and used each regulon's own orientation. All nulls used 2,000 draws. For the mean patient-level module change $T$, null A used the two-sided empirical p-value $(1 + \#\{|T_b| \geq |T_{\mathrm{obs}}|\})/2001$, whereas nulls B and C used the upper-tail empirical p-value $(1 + \#\{T_b \geq T_{\mathrm{obs}}\})/2001$. The latter tests whether the observed oriented change exceeds the random-target or random-module distribution; it does not test departures in both directions from that distribution. The minimum attainable empirical $p$ value was 1/2001.

### Supplementary Methods S7. Module-score decomposition, pooled display and maturity controls

The primary patient-level decomposition used offset-centered module scores oriented by the fixed pediatric effect directions (Figure 5C); the unoriented, offset-centered analysis was retained as secondary. Orientation aligns increases and decreases with their pediatric directions, so positive module change denotes directional agreement rather than an increase in every regulon's activity. Both score scales and their patient-level components are provided in Supplementary Data 6. The original decomposition specification designated unoriented scores as primary; the reporting hierarchy was subsequently changed to prioritize oriented scores, and the 55-regulon nomination was itself post hoc. Restriction to six cell-types does not establish that the composition share is a lower bound for all malignant cells.

The secondary descriptive pooled display used the six primary malignant cell-types among the 19 present in the pseudobulk data. Cell-type proportions were calculated from malignant cells contributing to pseudobulk units, pooled across patients separately at each stage and normalized over the six displayed types. Healthy cells and malignant cells outside those six types were not included in this denominator. Raw module activity was averaged across the 55 regulons and across cells within each cell-type, with scores derived from the vocabulary of the cell's own stage. The reweighting statistic used diagnosis activities $m_c^D$ with diagnosis or relapse pooled proportions:

$$\sum_c w_c^R m_c^D - \sum_c w_c^D m_c^D.$$

This raw pooled display is distinct from both the primary oriented and secondary unoriented patient-level decompositions, which use centered scores.

Maturity markers were obtained from Supplementary Table S3, sheet Cell markers, of Lambo et al. [2023]. Of 30 HSC and 30 monocyte markers, 29 and 30 were present in the adult matrix; for the combined HSC/progenitor and monocyte/GMP sets, 58 and 60 of 60 were present. Axis scores used AUCell over the top 5% of gene ranks. The module target unions contained 3,362 diagnosis and 3,444 relapse genes; those present in the adult matrix accounted for 13.5% and 13.8% of its genes. A separate, earlier sensitivity removed module targets from the axes rather than from regulons; this left 13 positive and one negative marker for the first gene-disjoint axis. These older results are retained under maturity_axes_legacy in Supplementary Data 5 and are not the marker-excluded-module analysis shown in Figure 5D. Random axes preserved positive and negative set sizes; detection-matched replacements were selected within 25 positions in the detection-ranked list of 20,054 expressed genes. Controls used 2,000 draws with seed 555.

For the intact-axis sensitivity shown in Figure 5D, maturity-marker genes were removed separately for each axis from all 201 regulon target sets before AUCell scoring and sample-level recentering. The 55 module members, pediatric orientations, full 23,250-gene ranking universe, top-5% cutoff and gene-order shuffle seed of 555 were retained. All module and background regulons retained targets, with a minimum of six detected genes. Module changes across the same 59 paired patients were regressed on changes in the intact axes. Regression intercepts were tested against zero using two-sided $t$ tests with 57 residual degrees of freedom; module changes used paired Wilcoxon signed-rank tests. Original permutation nulls were not reused for these modified scores. Full and modified-score regressions, target-retention audits and patient changes are in Supplementary Data 5, maturity_marker_exclusion. Higher axis scores indicate a shift toward primitive marker expression.

### Supplementary Methods S8. Functional classification and stagewise enrichment

The 55-regulon module comprised 32 positive-sign and 23 negative-sign TF-gene regulons. The expressed target backgrounds contained 5,969 genes at diagnosis and 6,767 at relapse. Ribosomal depletion removed 167 cytoplasmic RPL/RPS and mitochondrial MRPL/MRPS genes from foreground and background, excluding the RPS6K family and RPS19BP1 from the removal list.

For each TF, targets were pooled separately by TF-gene sign and tested against the same background as the pooled module. Classification used the adjusted $q$ values of neutrophil degranulation and eukaryotic translation elongation. A target set was classified as degranulation when its degranulation $q < 0.05$ and was no greater than its translation $q$; otherwise it was classified as translation when translation $q < 0.05$, or as neither when both were at least 0.05.

The stagewise GO Biological Process comparison used a common background of 7,586 genes: the union of targets of the 201 regulons under both vocabularies, restricted to genes expressed at both stages. Analyses were performed for all 55 regulons and separately for the positive-sign and negative-sign subsets. One-sided hypergeometric tests used gene sets with 10 to 500 background genes. Within each target group and ribosomal-depletion condition, Benjamini-Hochberg adjustment was applied jointly across terms and stage definitions. Diagnosis-only (1,128) and relapse-only (1,203) targets were compared by two-sided Fisher tests of term annotation, adjusted within each group. The analyses were repeated after ribosomal depletion.
