## Supplementary figures and images for "Single-cell RNA-seq pairing with ATAC-seq in computational multiomic analysis shapes inferred gene regulatory networks and longitudinal AML interpretation"

### Figure_S1_nomination_stability.png

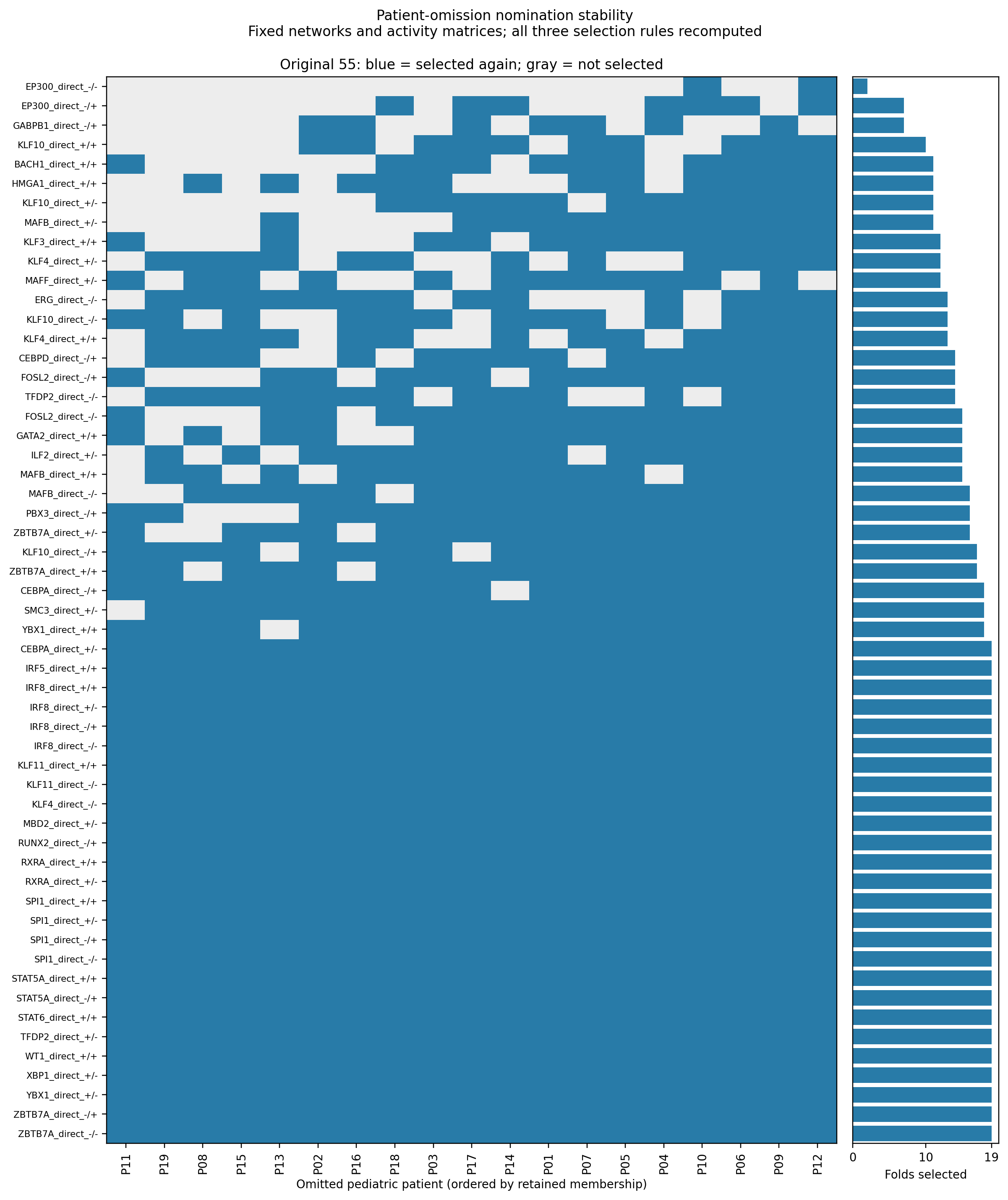

### Figure_S2_patient_influence.png

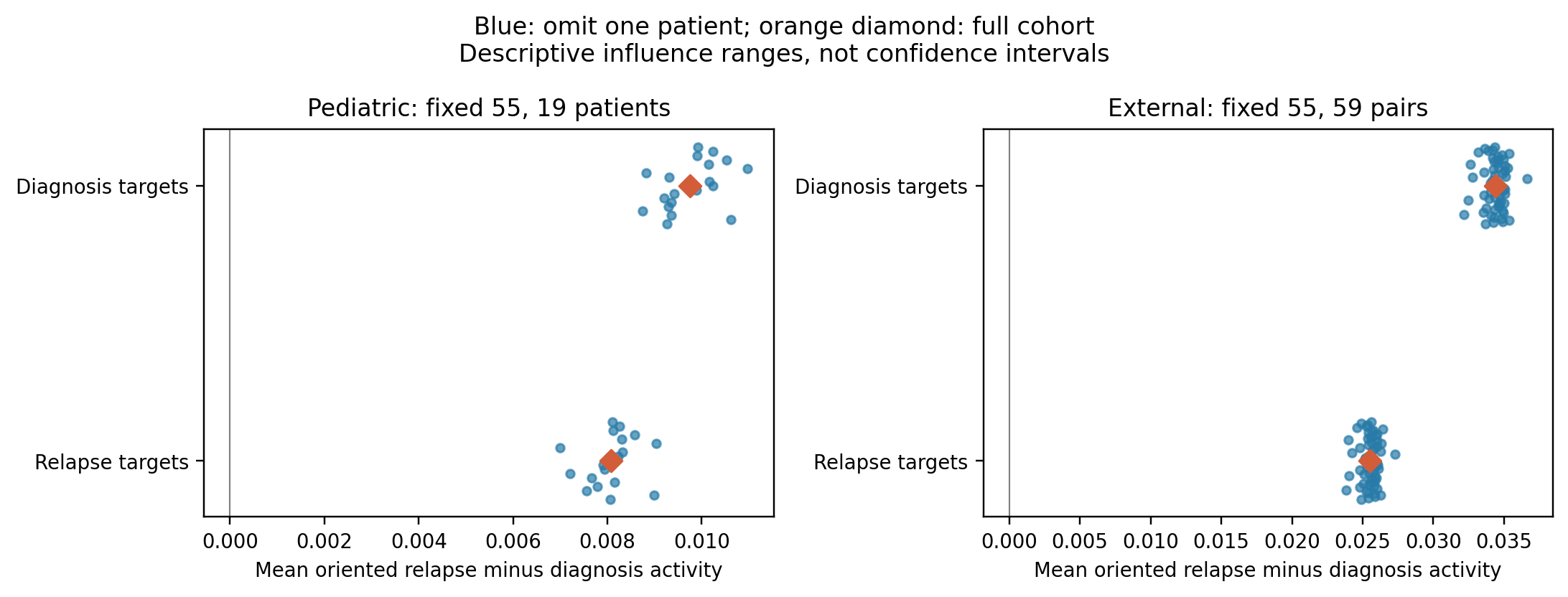

### Figure_S3_reuse_native_agreement.pdf

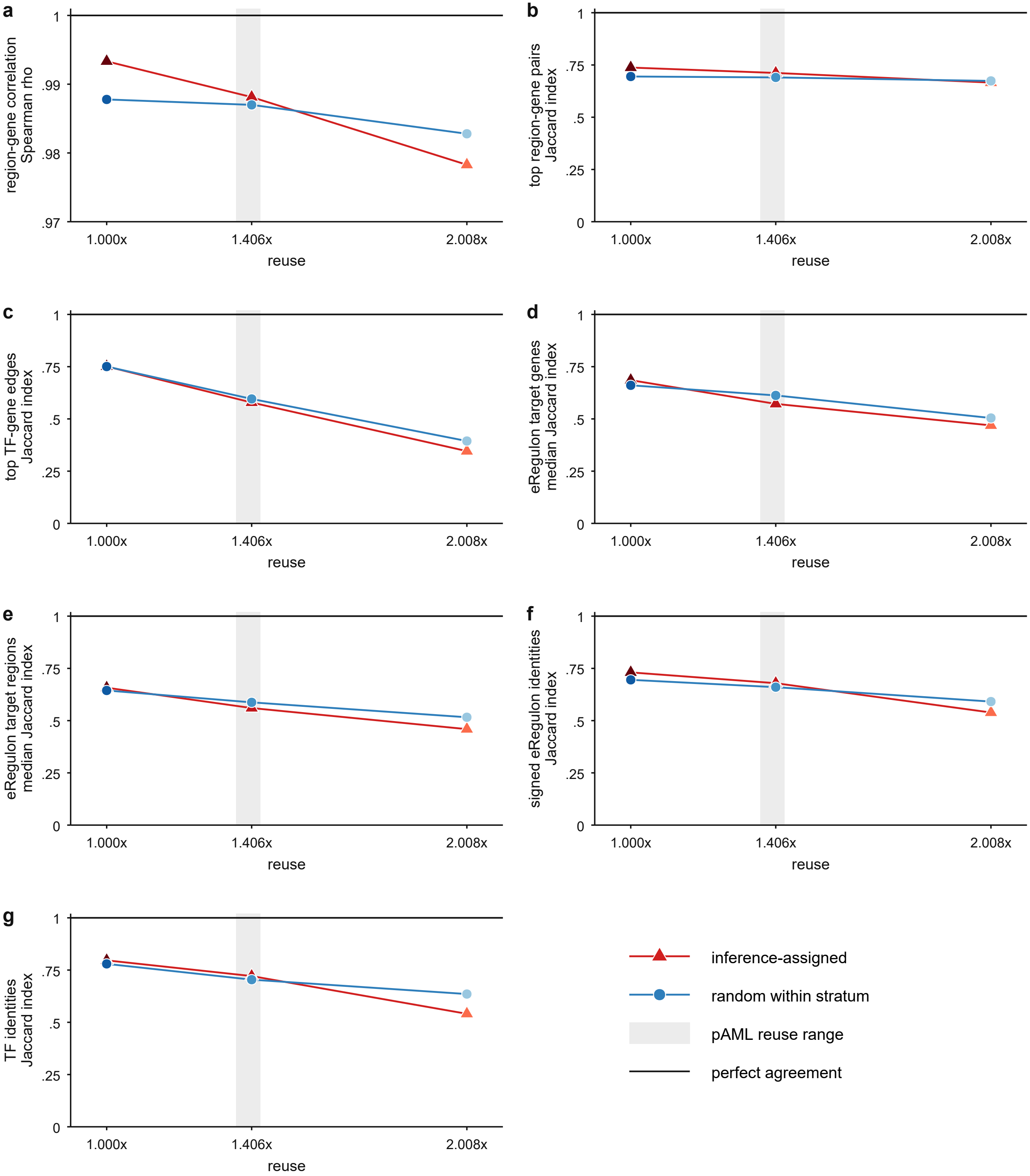

a
region-gene correlation
Spearman rho
1
.99
.98
.97
1.000x
1.406x
2.008x
reuse
b
top region-gene pairs
Jaccard index
1
.75
.5
.25
0
1.000x
1.406x
2.008x
reuse
c
top TF-gene edges
Jaccard index
1
.75
.5
.25
0
1.000x
1.406x
2.008x
reuse
d
eRegulon target genes
median Jaccard index
1
.75
.5
.25
0
1.000x
1.406x
2.008x
reuse
e
eRegulon target regions
median Jaccard index
1
.75
.5
.25
0
1.000x
1.406x
2.008x
reuse
f
signed eRegulon identities
Jaccard index
1
.75
.5
.25
0
1.000x
1.406x
2.008x
reuse
g
TF identities
Jaccard index
1
.75
.5
.25
0
1.000x
1.406x
2.008x
reuse
inference-assigned
random within stratum
pAML reuse range
perfect agreement

### Figure_S3_reuse_native_agreement.png

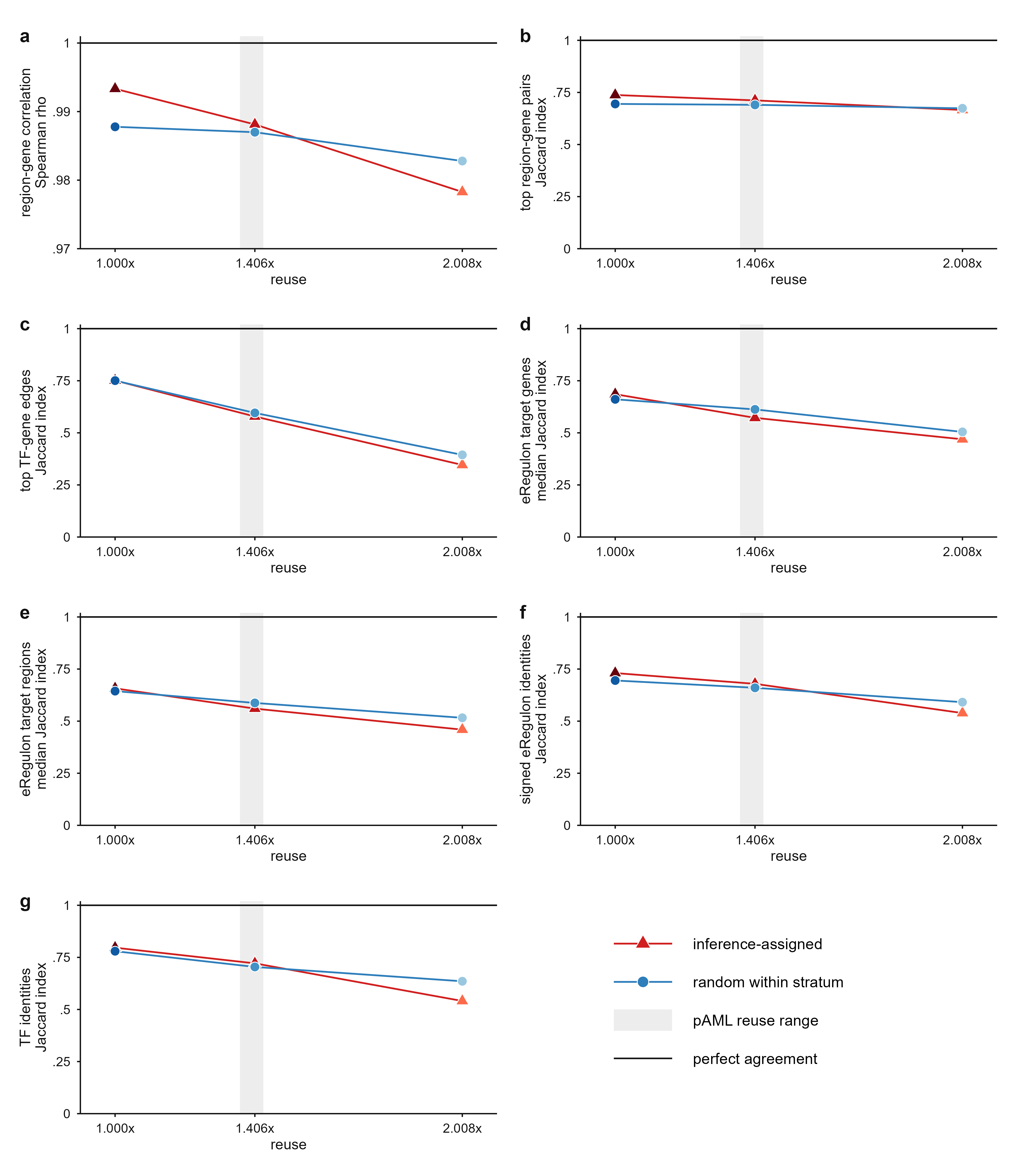
